# Mouse (*Mus*) and spiny mouse (*Acomys*) fibroblast secretomes define distinct trajectories of cardiac remodeling and repair

**DOI:** 10.64898/2026.12.15.774102

**Authors:** Alejandro Cardona-Monzonis, Ceren Agirman, Ilaria Perini, Su Ji Han, Sonny de Jong, Cornelis J. Boogerd, Sara Gil-Izquierdo, Hesther de Ruiter, Jantine Monshouwer-Kloots, Martijn Wehrens, Koen van Alst, Fujia Wang, Henk van den Toorn, Kelly E. Stecker, Tim Koopmans, Eva van Rooij

## Abstract

In most adult mammals, including humans and mice (*Mus musculus*), myocardial infarction leads to scarring and pathological remodeling that predispose to heart failure. Adult spiny mice (*Acomys spp*.), by contrast, repair the infarcted heart with limited remodeling. We hypothesized that differences in fibroblast-derived paracrine signaling contribute to these different outcomes and examined how *Mus* and *Acomys* cardiac fibroblast secretomes shape cardiomyocyte responses *in vitro* and *in vivo*. In human induced pluripotent stem cell-derived cardiomyocytes, *Mus* fibroblast-conditioned medium (FCM) induced stress and hypertrophy, impaired relaxation, and increased oxidative metabolism and susceptibility to hypoxia. Conversely, *Acomys* FCM attenuated stress, increased cell-cycle activity, and promoted glycolysis, while preserving contractile function and viability under hypoxia. These protective effects could be recapitulated in the injured *Mus* heart. Administration of *Acomys* FCM preserved cardiac function, reduced fibrosis, and lowered stress-marker expression relative to *Mus* FCM. Proteomic profiling showed that the *Mus* secretome contains inflammatory and matrix-remodeling factors, whereas the *Acomys* secretome is enriched for factors associated with cardioprotection and repair. Together, these findings identify the fibroblast secretome as an important modulator of pathological remodeling versus repair and demonstrate that paracrine signals from the *Acomys* fibroblasts can benefit a non-reparative host, offering a potential means to limit post-infarction remodeling.

## INTRODUCTION

Myocardial infarction (MI) is a manifestation of ischemic heart disease, the leading cause of death worldwide^1^. MI occurs when coronary blood flow is interrupted, causing ischemia and cardiomyocyte loss^2^ followed by the formation of a scar^3^. Although scar formation stabilizes the injured myocardium^3,4^, subsequent pathological remodeling compromises cardiac function and can lead to heart failure^5^. Despite advances in reperfusion and pharmacological therapies, 55.5 million people live with heart failure, with 34.5% of these cases attributable to ischemic heart disease^6^. Given the absence of available curative therapies, identifying mechanisms that can limit pathological remodeling and prevent the progression from myocardial injury to heart failure remains a major unmet clinical need.

Spiny mice (*Acomys spp.*, hereafter *Acomys*) exhibit an unusual capacity for which tissue injury does not always equate with excessive fibrosis and pathological repair. Following skin injury, *Acomys* can regenerate multiple tissue components whereas common laboratory mice (*Mus musculus,* hereafter *Mus*) heal through scar formation^7,8^. Our previous work extended these observations to the heart, demonstrating that scar formation in infarcted *Acomys* hearts can exist without triggering pathological remodeling events. Despite comparable initial myocardial damage upon injury, *Acomys* hearts stabilize and partially recover cardiac performance, whereas the hearts of mice and humans undergo progressive ventricular dilation, scar expansion and functional decline^9,10^. These findings challenge the conventional view that deterioration is an unavoidable consequence of injury to the adult mammalian heart and provide a natural comparison in which closely related adult mammals resolve the same injury through opposing tissue states.

Alongside these favorable cardiac outcomes, surviving cardiomyocytes in *Acomys* exhibit an attenuated induction of the cardiomyocyte stress markers *Nppa* and *Nppb*^9^. By contrast, in *Mus*, these markers are strongly induced close to the injury in response to mechanical destabilization^11^, humoral signaling^12^, and myocardial stress^13,14^. This suggests that surviving *Acomys* cardiomyocytes are better equipped to operate under increased workload. Whether this reflects intrinsic cardiomyocyte properties, a more favorable extrinsic environment, or both, remains incompletely understood. Comparing these species therefore offers a way to explore how the injured myocardium in adult mammals can support cardiomyocyte adaptation rather than sustained stress after MI.

After ischemic injury, surviving cardiomyocytes respond within a multicellular context^15^, where neighboring cells can influence their behavior either through direct contact^16^, changes in the extracellular matrix^17^, or paracrine signaling^18^. Fibroblasts occupy a central position within this environment, as their enrichment in the scar starts to increasingly dominate the cellular landscape as the infarct matures^3,19^. Moreover, fibroblasts undergo a stress-induced activation, which is associated with increased proliferation, matrix production, and secretion of a broad repertoire of growth factors, cytokines, and matricellular proteins^19,20^. Due to their proximity, activated fibroblasts present in the scar closely interact with surviving cardiomyocytes that flank the infarct^11^, to which they can influence compensatory responses^20,21^. Some of these interactions may help the heart cope with an acute loss of function, for example by stimulating survival^22^ and promoting hypertrophic growth^23,24^ to preserve stroke volume. Nevertheless, persistent activation can have a detrimental impact on cardiomyocytes, trigger inflammatory responses, and further deteriorate function promoting adverse prognosis^19,25,26^.

The more favorable cardiac repair observed in some species raises the possibility that differences in fibroblast output could be an important variable distinguishing repair from pathological remodeling. However, whether fibroblast-cardiomyocyte interactions contribute to the contrasting outcomes in *Acomys* and *Mus* heart repair currently remains unresolved. Here, we investigated how interactions between cardiac fibroblasts and cardiomyocytes differ between *Acomys* and *Mus*, and whether fibroblast-derived signals alone can reproduce these contrasting responses in human cardiomyocytes. Our data indicate that paracrine signals are sufficient to elicit divergent cardiomyocyte responses: the *Acomys* fibroblast secretome lowers cardiomyocyte stress and supports metabolic and contractile resilience, whereas the *Mus* secretome induces hypertrophy and compromises cardiomyocyte function. These effects extend to the injured heart, where administration of *Acomys* fibroblast secretome to infarcted *Mus* hearts better preserves cardiac function, reduces fibrosis, and attenuates stress-marker expression relative to the *Mus* secretome. Together, these findings establish fibroblast-derived paracrine signals as key determinants of cardiomyocyte resilience versus dysfunction and demonstrate that signals from a reparative species can confer functional benefits in a non-reparative host, opening new avenues to limit pathological remodeling after ischemic injury.

## RESULTS

### Species-specific fibroblast cues shape cardiomyocyte stress

NPPA is a key marker of cardiomyocyte stress induced in cardiomyocytes surrounding the infarct region^11,13,14^. Our previous transcriptomic analysis after MI revealed a blunted *Nppa* stress response in *Acomys* compared with *Mus*^9^. To further resolve how cardiomyocyte stress is distributed across the injured heart and the differences in protein expression between species, we examined the abundance and spatial localization of NPPA protein after MI in adult *Acomys* and *Mus* hearts. Immunofluorescence revealed that NPPA was predominantly localized in cardiomyocytes in the border zone adjacent to the infarct of both *Mus* and *Acomys*. Although both species exhibited a stress response following MI, NPPA induction was more pronounced in *Mus* than in *Acomys* at both 4 and 14 days post-MI (**Fig. 1a-b** and **Supplementary Fig. 1a**).

**Figure 1.**
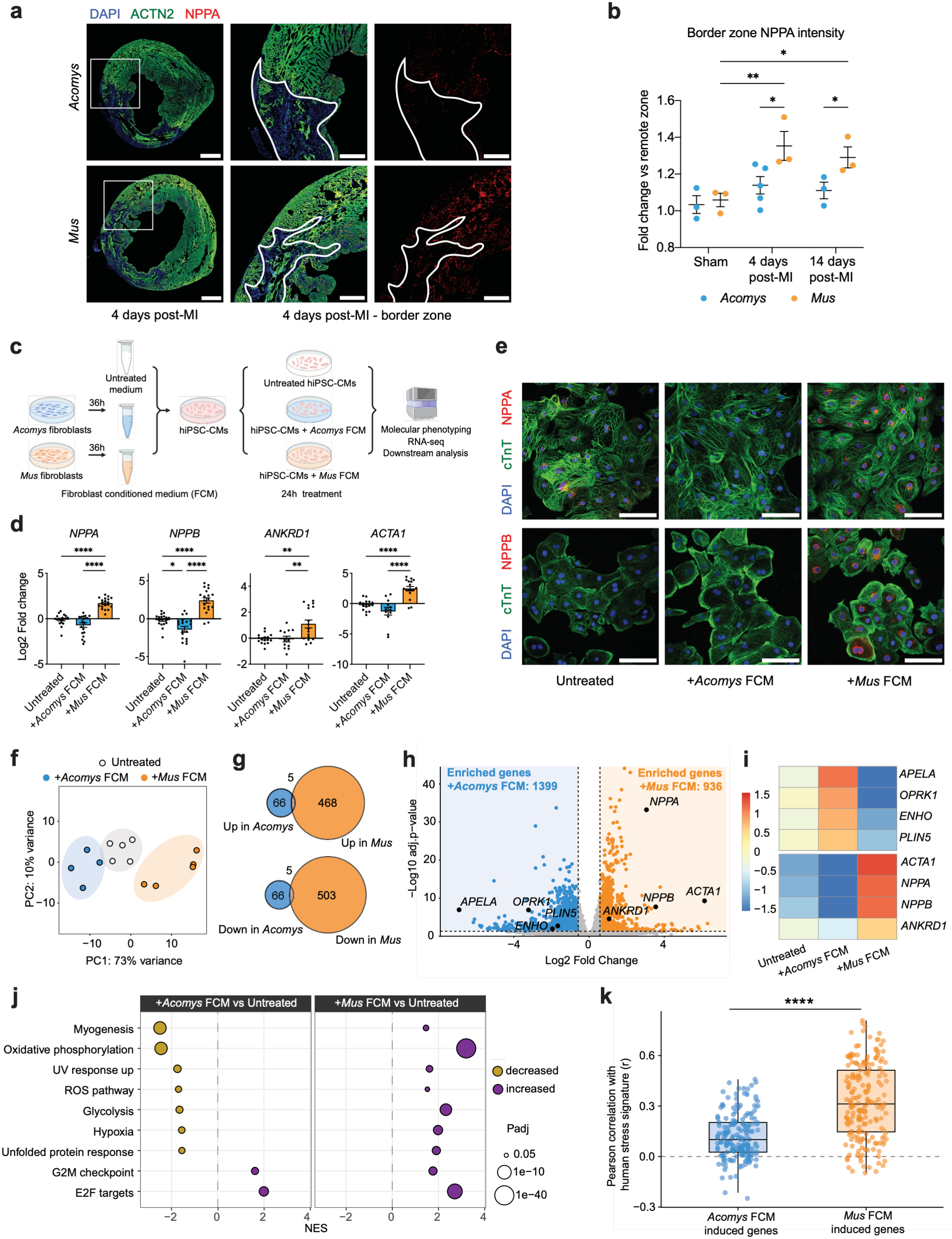
*Acomys* and *Mus* cardiac fibroblast secretomes drive opposite cardiomyocyte phenotypes. **a.** Representative examples of immunofluorescence staining for ACTN2, NPPA, and DAPI in *Mus* and *Acomys* hearts 4 days post-MI. Boxes show portions of the border zone. Injury borders are highlighted. Scale bar 1000 μm (overview), 500 μm (magnified view). **b.** Mean NPPA fluorescence intensity in the border zone of *Acomys* and *Mus* hearts normalized to remote zone. Each dot represents one animal (Sham: *Acomys*, n=3; *Mus*, n=3. 4 days post-MI: *Acomys*, n=5; *Mus*, n=3. 14 days post-MI: *Acomys*, n=3; *Mus*, n=3). **c.** Workflow for FCM collection and 1-day treatment of hiPSC-CMs, followed by molecular phenotyping and downstream analyses. **d.** Relative log_2_ fold change mRNA expression of the indicated stress-associated genes in hiPSC-CMs untreated or treated with *Acomys* or *Mus* FCM, measured by RT-qPCR, normalized to *RPL32* and *GUSB* and untreated hiPSC-CMs. *NPPA* and *NPPB* (n=19,19,19; from 5 differentiations); *ACTA1* and *ANKRD1* (n=16,12,17; from 4 differentiations). **e.** Representative examples of immunofluorescence staining for cTnT, NPPA or NPPB, and DAPI in hiPSC-CMs untreated or treated with *Acomys* or *Mus* FCM. Scale bar 100 μm. **f.** Principal component analysis (PCA) of RNA-seq profiles from hiPSC-CMs (n=5,4,5). **g.** Venn diagrams of upregulated (upper) and downregulated (lower) genes following *Acomys* or *Mus* FCM treatment relative to untreated samples. **h.** Volcano plot of differential expression (|log_2_ fold change| >0.58 -fold change >1.5-, and adjusted P<0.05) between hiPSC-CMs treated with *Acomys* and *Mus* FCM. Representative genes are indicated. **i.** Heatmaps of representative genes highlighted in **h**. **j.** Gene set enrichment analysis (GSEA) showing selected Hallmark terms enriched in hiPSC-CMs treated with *Acomys* or *Mus* FCM compared with untreated hiPSC-CMs. **k.** Correlations between the top 200 genes upregulated in hiPSC-CMs following treatment with *Acomys* or *Mus* FCM and a cardiomyocyte stress signature in GTEx human left ventricular samples. Sample sizes are listed in this group order: untreated, +*Acomys* FCM, and +*Mus* FCM, unless otherwise stated. Graphs show the mean ± SEM. Statistical significance was determined by one-way ANOVA with Tukey’s multiple-comparisons test or, for non-normally distributed data, Kruskal-Wallis with Dunn’s multiple-comparisons test. Correlation distributions in **k** were compared by one-sided Wilcoxon rank-sum test. *P<0.05; **P<0.01; ***P<0.001; ****P<0.0001.

Having established a species difference in *Nppa*-associated stress following MI, we next explored the hypothesis that interactions within the injured myocardium contribute to these differences, whereby altered fibroblast-cardiomyocyte communication influences the magnitude of this response. To experimentally address this, we developed an *in vitro* model based on the co-culturing of human induced pluripotent stem cell-derived cardiomyocytes (hiPSC-CMs) together with immortalized activated cardiac fibroblasts from either *Acomys* or *Mus.* We capitalized on the propensity of fibroblasts to spontaneously acquire an activated phenotype upon culturing on rigid plastic surfaces^27^, as reflected by the formation of α-SMA-positive stress fibers and F-actin bundles (marked with phalloidin) (**Supplementary Fig. 2a**). Using hiPSC-CMs as a shared third-species recipient enabled us to compare fibroblast effects independently of intrinsic species-specific cardiomyocyte properties. We initially co-cultured cells for 1 day to determine acute effects and found that co-culturing *Mus* cardiac fibroblasts with human cardiomyocytes induced a potent stress-associated gene program marked by increased expression of *NPPA, NPPB, ACTA1* and *ANKRD1*^13^ in hiPSC-CMs, while co-cultures with *Acomys* cardiac fibroblasts induced a limited stress response (**Supplementary Fig. 2b-d**). To determine whether these responses relied on a direct fibroblast-cardiomyocyte interaction or could be elicited by secreted signals alone, we treated hiPSC-CMs for 1 day with *Acomys* or *Mus* fibroblast-conditioned medium (FCM) (**Fig. 1c**). *Mus* FCM similarly induced a stress-associated gene program in cardiomyocytes, whereas *Acomys* FCM drove the opposite transcriptional response (**Fig. 1d**), a finding mirrored at the protein level, as confirmed by NPPA and NPPB immunofluorescence (**Fig. 1e**).

To better characterize these acute cardiomyocyte responses, we performed RNA sequencing on untreated and FCM-treated hiPSC-CMs. Principal component analysis (PCA) showed a clear and opposing separation between hiPSC-CMs treated with *Mus* or *Acomys* FCM (**Fig. 1f**). The two secretomes induced distinct transcriptional responses (1113 DEGs) relative to untreated cardiomyocytes, with only 10 DEGs shared (**Fig. 1g**). Direct comparison of the treatments confirmed that *Mus* FCM induced stress markers *NPPA, NPPB, ACTA1* and *ANKRD1,* while *Acomys* FCM induced genes associated with cardiovascular adaptation, metabolic resilience and stress-protective signaling including *APELA*^28^*, OPRK1*^29^*, PLIN5*^30^ and *ENHO*^31^ (**Fig. 1h-i**). Gene set enrichment analysis (GSEA) further highlighted the divergent response of cardiomyocytes to FCM (**Fig. 1j**). *Mus* FCM enhanced myogenesis-associated transcription and induced broad metabolic reprogramming, accompanied by enrichment of reactive oxygen species (ROS) and hypoxia-related pathways. These transcriptional programs were reduced following *Acomys* FCM treatment (**Fig. 1j**). Both FCM treatments induced transcriptional signatures associated with cell-cycle progression. However, assessment of cell-cycle markers revealed a modest but significant increase in the proportion of Ki67+ and EdU+ cardiomyocytes following *Acomys* FCM, while these proportions decreased following *Mus* FCM (**Supplementary Fig. 3a,b**). To assess human relevance of these findings, we analyzed Genotype-Tissue Expression (GTEx)^32^ bulk RNA-sequencing data from non-diagnosed human left ventricles from more than 400 individuals. Hearts with higher expression of cardiomyocyte stress genes (*NPPA*, *NPPB*, *ACTA1*, *MYH7*, *ANKRD1*, *XIRP1*, *XIRP2* and *DES)*^13^ also expressed genes induced by *Mus* FCM more strongly than those induced by *Acomys* FCM (**Fig. 1k)**.

Together, our findings identified two distinct cardiomyocyte trajectories induced by *Mus* and *Acomys* fibroblast secretomes. Factors secreted by activated *Mus* fibroblasts promoted a coordinated stress, myogenic and metabolic remodeling program, while activated *Acomys* fibroblasts secreted factors that attenuated stress, supported cardiomyocyte cell-cycle activity and suppressed gene programs associated with cellular damage.

### *Mus* FCM induces hypertrophy and impairs cardiomyocyte function

The opposing effects of *Acomys* and *Mus* FCM on myogenic transcriptional programs (**Fig. 1j**) suggested that fibroblast-derived signals may also influence the molecular machinery underlying cardiomyocyte contractility. To explore this, we examined our RNA-seq data for genes associated with sarcomere organization and muscle contraction, and found an increased expression after *Mus* and decreased expression after *Acomys* FCM treatment, relative to controls (**Fig. 2a**). Because induction of sarcomeric genes after 1 day, even alongside natriuretic peptides, may represent a reversible, potentially adaptive response, we examined whether these effects resolved or developed into a lasting program by extending FCM exposure to 14 days, with treatment every other day. Stress- and border zone-associated genes remained highly expressed following 14 days of *Mus* FCM treatment, with no delayed response after *Acomys* FCM (**Fig. 2b**). We observed a concomitant increase in the expression of genes involved in sarcomere organization (e.g. *ACTC1* and *MYL2*) and calcium handling and electrophysiological function (e.g. *CASQ2* and *KCNJ2*) (**Fig. 2b**). The persistence of stress-associated genes together with continued sarcomere addition prompted us to investigate how these transcriptional changes translate into cardiomyocyte structure and function. Whereas short-term exposure did not affect cardiomyocyte size, prolonged exposure to *Mus* FCM significantly increased hiPSC-CM area without a corresponding improvement in sarcomere organization. In contrast, *Acomys* FCM had no detectable effect on either parameter **(Fig. 2c,d)**. Consistent with this increase in cell size, *Mus* FCM-treated hiPSC-CMs exhibited significantly higher forward-scatter values by flow cytometry after 14 days of treatment (**Fig. 2e** and **Supplementary Fig. 4a**).

**Figure 2.**
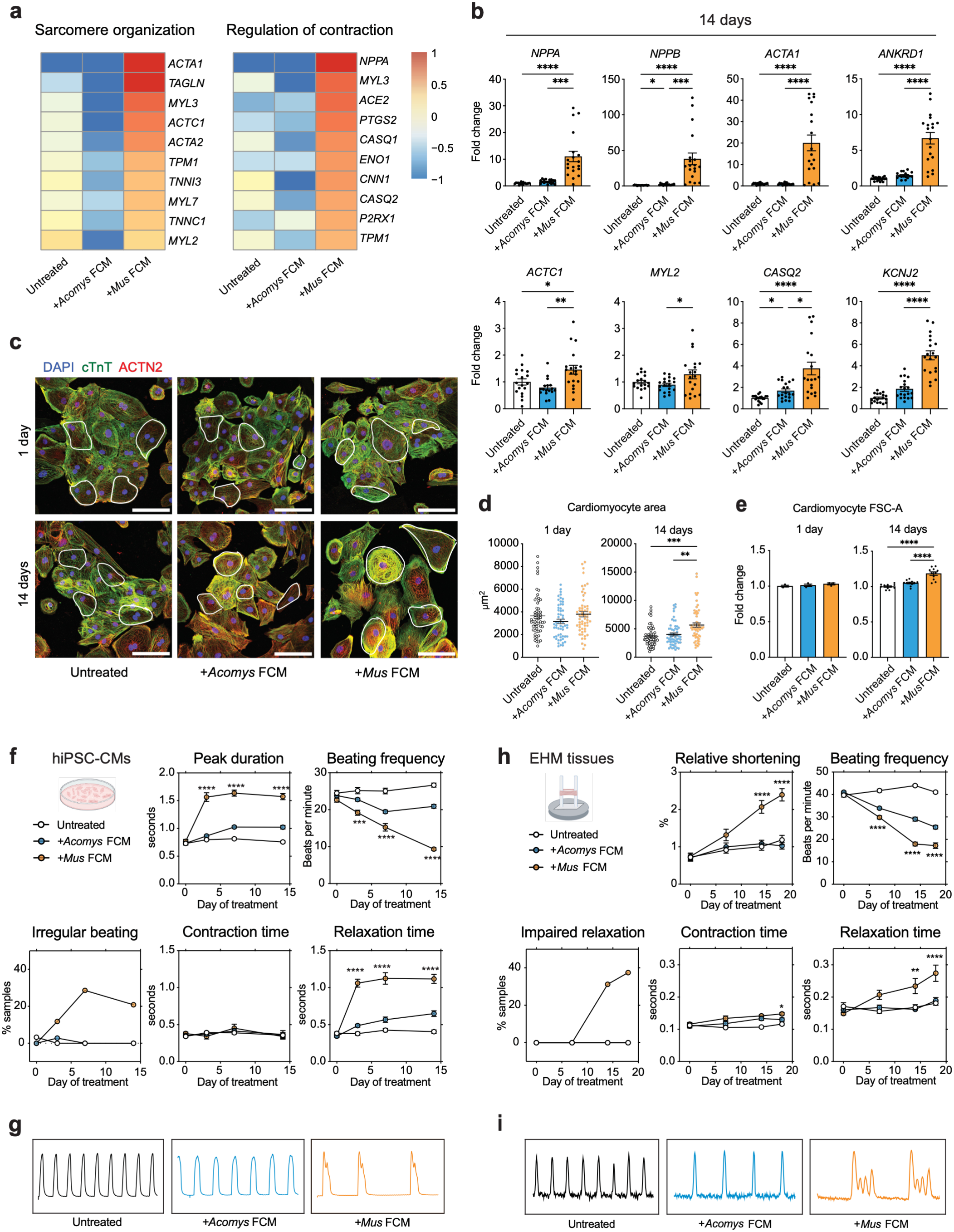
*Mus* fibroblast-conditioned medium induces cardiomyocyte hypertrophy and contractile dysfunction. **a.** Heatmaps of genes associated with sarcomere organization and regulation of muscle contraction in the RNA-seq dataset of Fig. 1**. b.** Relative mRNA expression of cardiomyocyte stress, contractility, and maturation markers after 14 days of treatment, measured by RT-qPCR, and normalized to *RPL32*, *GUSB* and untreated hiPSC-CMs. (*NPPA, NPPB, ACTA1*: n=18,18,19; *CASQ2, KCNJ2, MYL2*: n=18,19,19; *ANKRD1*: n=17,16,18; *ACTC1*: n=18,17,19; from 6 differentiations). **c.** Representative immunofluorescence staining for cTnT, ACTN2, and DAPI after 1 or 14 days of treatment. White outlines indicate randomly selected cardiomyocytes used for area quantification. Scale bar 100 µm. **d**. Area of hiPSC-CMs after 1 or 14 days of treatment. Each dot represents one cardiomyocyte (n=60,60,60; from 3 differentiations). Wells analyzed were the experimental units. **e.** Forward scatter area (FSC-A) of hiPSC-CMs after 1 or 14 days of treatment, normalized to the corresponding control. Each dot represents one biological replicate (day 1, n=3,3,3 from 3 differentiations; day 14, n=11,11,11 from 5 differentiations). **f.** Time-course of peak duration, beating frequency, contraction time, relaxation time, and the proportion of samples with irregular beating in hiPSC-CMs (day 0, n=31,30,32; day 3, n=33,36,33; day 7, n=29,30,34; day 14, n=24,22,21; all time points used the same 3 differentiations). Only comparisons between +*Acomys* FCM and +*Mus* FCM are shown. **g.** Representative contraction traces from the 2D cultures in **f**. x-axis represents time. **h.** Time-course analysis of relative shortening, beating frequency, contraction time, relaxation time, and impaired relaxation in engineered human myocardium tissues (n=15,13,15; from the same 3 differentiations for each time point). Only comparisons between +*Acomys* FCM and +*Mus* FCM are shown. **i.** Representative EHM contraction traces from **h**. x-axis represents time. Sample sizes are listed in this group order: untreated, +*Acomys* FCM, and +*Mus* FCM. Data are shown as mean ± SEM. Statistical significance in **b, d** and **e** was assessed by one-way ANOVA with Tukey’s multiple-comparisons test or, for non-normally distributed data, Kruskal-Wallis followed by Dunn’s multiple-comparisons test. Time-course data in **f** and **h** were analyzed by two-way ANOVA followed by multiple-comparisons testing; only comparisons between *Acomys* and *Mus* FCM are shown. *P<0.05; **P<0.01; ***P<0.001; ****P<0.0001.

To assess cardiomyocyte contractile function, we longitudinally monitored hiPSC-CM cultures throughout the 14-day treatment period. *Mus* FCM exposure progressively altered contractile dynamics, significantly prolonging contraction-peak duration and reducing beating frequency, whereas *Acomys* FCM-treated cultures largely retained baseline cardiomyocyte behavior (**Fig. 2f,g**). The prolonged contraction-peak duration was primarily attributable to delayed relaxation, with contraction time remaining comparable between conditions. Moreover, while untreated and *Acomys* FCM-treated cultures maintained regular beating patterns, more than 20% of *Mus* FCM-treated samples showed rhythm irregularities from 7 days onward **(Fig. 2f,g**), a feature of contractile dysfunction associated with pathological remodeling^33^. To determine whether these functional alterations would impact function in a more physiologically relevant tissue context, we next examined three-dimensional engineered human myocardium (EHM) tissues. This system allows cardiomyocyte contraction and relaxation to be assessed within an organized, mechanically coupled tissue rather than as individual cells^34,35^. Consistent with reduced beating frequency and delayed relaxation observed in two-dimensional cultures, *Mus* FCM-treated EHM tissues exhibited a marked reduction in contraction frequency and prolonged relaxation. More than 30% of these tissues initiated a subsequent contraction before completing relaxation, indicative of a disrupted contraction-relaxation cycle. By contrast, *Acomys* FCM-treated tissues remained functionally closer to their respective controls (**Fig. 2h,i**).

Together, these findings indicate that prolonged exposure to *Mus* fibroblast-secreted signals not only sustains a cardiomyocyte stress-associated transcriptional response, but also promotes hypertrophic growth, disrupts the temporal coordination of contraction and relaxation, and compromises the regularity of spontaneous beating. In contrast, factors derived from *Acomys* fibroblasts largely preserved control-like contractile behavior, highlighting the divergent effects of fibroblast-derived signals on cardiomyocyte function.

### *Acomys* and *Mus* fibroblast secretomes drive glycolytic versus oxidative stress-associated metabolism

Metabolic adaptation is central to how cardiomyocytes respond to injury, where the relative reliance on mitochondrial oxidative phosphorylation and glycolysis can shape cardiomyocyte stress, survival and repair^36^. The metabolic signatures identified in our earlier RNA-seq analysis prompted us to investigate whether fibroblast secretomes alter the pathways governing energy production and the response to oxygen limitation. After 1 day, *Mus* FCM treatment increased the expression of genes involved in mitochondrial respiration, ROS signaling, and hypoxia responses, whereas *Acomys* FCM treatment led to a reduction (**Fig. 3a**). Seahorse analysis showed that short-term *Mus* FCM exposure increased basal respiration without affecting maximal or spare respiratory capacity (**Supplementary Fig. 5a,b**). Long-term *Mus* FCM exposure, however, significantly increased both maximal and spare respiratory capacity (**Fig. 3b,c and Supplementary Fig. 5c**), indicating an enhanced capacity for mitochondrial respiration under increased metabolic demand. Mitochondrial components (*NDUFA13*, *COX6B1*, *UQCRQ*, and *ATP5F1B)* were transcriptionally reduced only in cardiomyocytes exposed to *Acomys* FCM, but not in those exposed to *Mus* FCM (**Supplementary Fig. 5d**).

**Figure 3.**
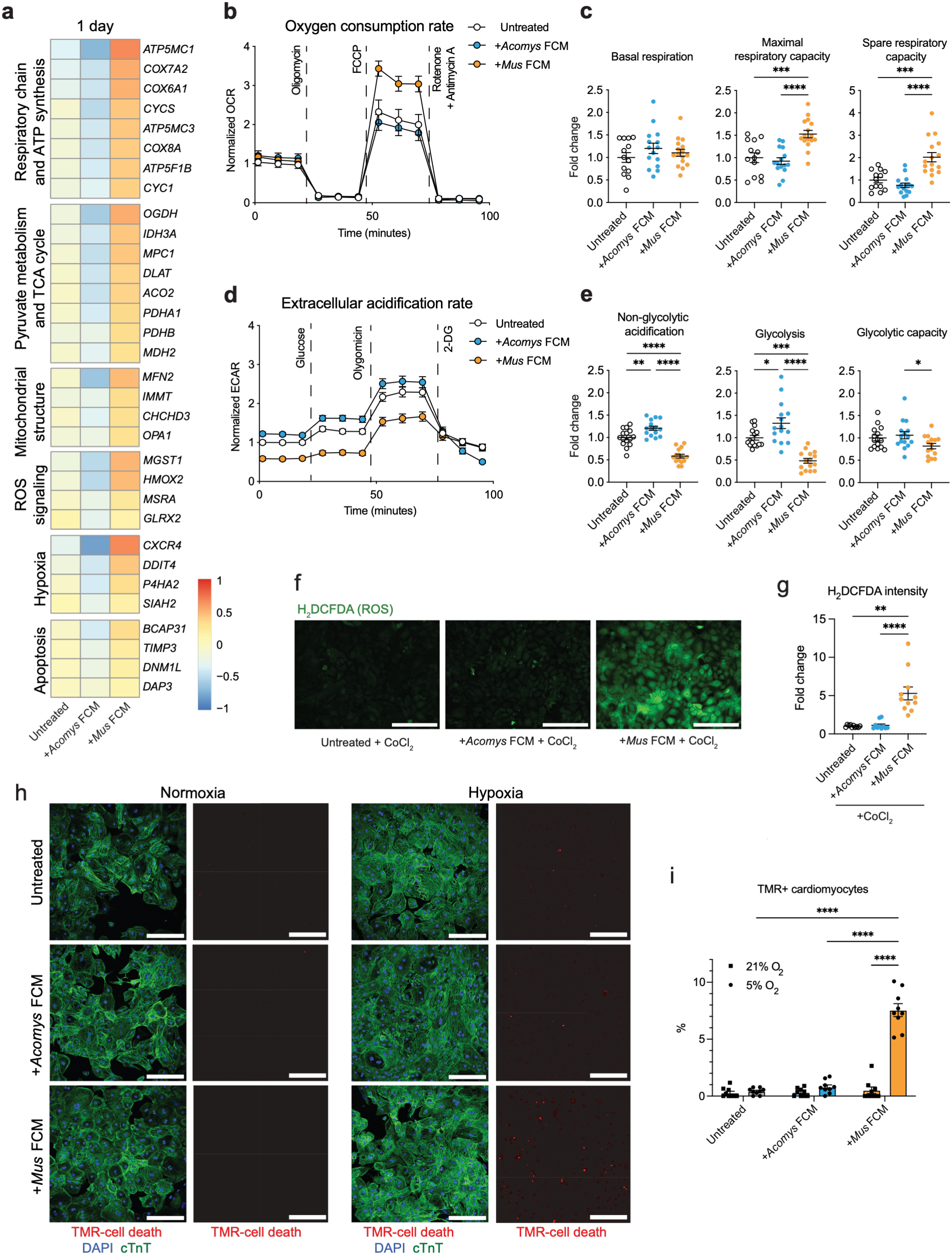
*Acomys* FCM favors a reparative metabolism while *Mus* FCM increases hypoxia susceptibility. **a.** Heatmap of metabolism-related gene expression in the RNA-seq dataset from Fig. 1**. b.** Normalized oxygen consumption rate (OCR) of hiPSC-CMs untreated or treated for 14 days with *Acomys* or *Mus* FCM, measured using a Seahorse assay. Oligomycin, FCCP, and rotenone plus antimycin A were added at the indicated time points. OCR was normalized to cell number and the untreated condition. **c.** Basal respiration, maximal respiratory capacity, and spare respiratory capacity calculated from **b**. (n=13,15,16; from 3 differentiations). **d.** Normalized extracellular acidification rate (ECAR) of hiPSC-CMs untreated or treated for 14 days with *Acomys* or *Mus* FCM. Glucose, oligomycin, and 2-deoxyglucose were added at the indicated time points. ECAR was normalized to the control treatment and cell number. **e.** Non-glycolytic acidification, glycolysis, and glycolytic capacity calculated from **d.** (n=15,15,15; from 3 differentiations). **f.** Representative H_2_DCFDA fluorescence images showing reactive oxygen species (ROS)-associated fluorescence in hiPSC-CMs untreated or treated for 14 days with *Acomys* or *Mus* FCM, and exposed to 100 µM CoCl₂ during the final 36h. Scale bar 100 µm. **g.** Quantification of H_2_DCFDA fluorescence intensity in **f**, normalized to untreated hiPSC-CMs (n=10,10,11; from 3 differentiations). **h.** Representative immunofluorescence staining for cTnT, TMR-labeled cell death, and DAPI in hiPSC-CMs untreated or treated for 14 days with *Acomys* or *Mus* FCM and under normoxia (21% O₂) or hypoxia (5% O₂). Scale bar 200 µm. **i.** Percentage of TMR-positive cardiomyocytes under normoxia or hypoxia. Each dot represents one biological replicate (n=9,9,9; from 3 differentiations). Sample sizes are listed in this group order: untreated, +*Acomys* FCM, and +*Mus* FCM. Data are shown as mean ± SEM. Statistical significance in **c, e,** and **g** was assessed by one-way ANOVA with Tukey’s multiple-comparisons test or, for non-normally distributed data, Kruskal-Wallis with Dunn’s multiple-comparisons test. Data in **i** were analyzed by two-way ANOVA with Tukey’s multiple-comparisons testing. *P<0.05; **P<0.01; ***P<0.001; ****P<0.0001.

We next asked whether increased respiration following prolonged *Mus* FCM exposure was accompanied by changes in glycolytic activity. Although earlier RNA-seq analysis showed alterations in glycolysis-related genes after 1 day of treatment, glycolytic activity was unchanged at this stage (**Supplementary Fig. 5e,f**). However, after 14 days of treatment, *Mus* FCM reduced glycolytic capacity, glycolysis and non-glycolytic acidification, the latter two of which increased with *Acomys* FCM, indicating that metabolic rewiring of cardiomyocytes emerges gradually in response to sustained FCM exposure (**Fig. 3d,e and Supplementary Fig. 5g**). Accordingly, the ratio of extracellular acidification rate to oxygen consumption rate (ECAR/OCR) was lower in *Mus* FCM-treated cardiomyocytes, consistent with pyruvate being preferentially oxidized in mitochondria instead of being converted to lactate. *Acomys* FCM did not alter this ratio (**Supplementary Fig. 5h**). Together, these findings show that *Mus* FCM shifts cardiomyocytes toward oxidative metabolism, with increased mitochondrial respiration and reduced glycolytic activity, whereas *Acomys* FCM shifts them toward glycolysis.

The change in oxidative metabolism in *Mus* FCM-treated cardiomyocytes carries two potential costs. Greater reliance on respiration with less glycolytic capacity in reserve increases oxygen dependence. Higher electron transport flux can raise the production of reactive oxygen species (ROS), which damage cells when they exceed antioxidant defenses. To examine whether prolonged FCM exposure altered ROS accumulation and the response to hypoxic stress, we measured intracellular ROS using the fluorescent probe H₂DCFDA. Compared to *Acomys* FCM treated-cardiomyocytes, *Mus* FCM-treated cardiomyocytes already showed mildly elevated ROS under basal conditions (**Supplementary Fig. 6a,b**). This difference was amplified by the hypoxia-mimetic agent CoCl₂, raising ROS levels approximately five-fold above those in control and *Acomys* FCM-treated cells (**Fig. 3f,g**). We next tested whether this oxidative stress translated into reduced survival under low oxygen conditions. Cell death, assessed by TUNEL staining, did not differ between hypoxic (5% O₂) and normoxic (21% O₂) conditions after 1 day (**Supplementary Fig. 6c,d**). However, after 14 days of hypoxia, *Mus* FCM increased the proportion of TUNEL-positive cardiomyocytes from 0.3% to 7.5%, whereas *Acomys* FCM did not significantly increase cell death relative to untreated controls (**Fig. 3h,i**). Together, these findings link the oxidative metabolic phenotype induced by *Mus* FCM to increased ROS burden and heightened susceptibility to sustained hypoxia. Although enhanced respiratory capacity under prolonged *Mus* FCM exposure may help meet the energetic demands of cardiomyocyte growth, the accompanying reduction in glycolytic activity may limit adaptation when oxygen becomes scarce. In contrast, *Acomys* FCM-treated cardiomyocytes showed greater glycolytic activity and remained viable under prolonged hypoxia. Whether this metabolic tendency contributes to their improved survival remains to be established.

### *Acomys* FCM attenuates post-infarction cardiac remodeling in non-reparative hearts

Cardiomyocytes in the injured heart respond within a perfused, inflamed and continuously remodeling tissue that our culture system cannot reproduce. To test whether the effects of *Acomys* and *Mus* FCM on cardiomyocyte contractility and metabolism *in vitro* translated into differences in cardiac recovery and remodeling *in vivo*, we set out to examine the impact of the different secretomes in the non-reparative mouse heart. In uninjured mice, intramyocardial injection of either FCM left cardiac function, molecular and structural parameters unchanged, with one exception: *Mus* FCM increased cardiomyocyte size locally at the injection site (**Supplementary Fig. 7a-i**). After injury (**Fig. 4a**), the hearts receiving *Mus* FCM showed a pronounced increase in *Nppa* and *Nppb* expression, whereas their expression did not differ significantly from sham in the *Acomys*-FCM treated group (**Fig. 4b**). The same pattern held for the stress- and border zone-associated genes *Ankrd1*, *Uchl1* and *Myh7*, and for the fibrosis-associated genes *Col1a1* and *Col3a1*, whereas *Acta1* and *Tagln2* were unchanged (**Supplementary Fig. 8a**). NPPA protein was confined to the border zone in all injured hearts and, mirroring its transcript, was significantly more abundant only after injection of untreated medium or *Mus* FCM (**Fig. 4c,d**).

**Figure 4.**
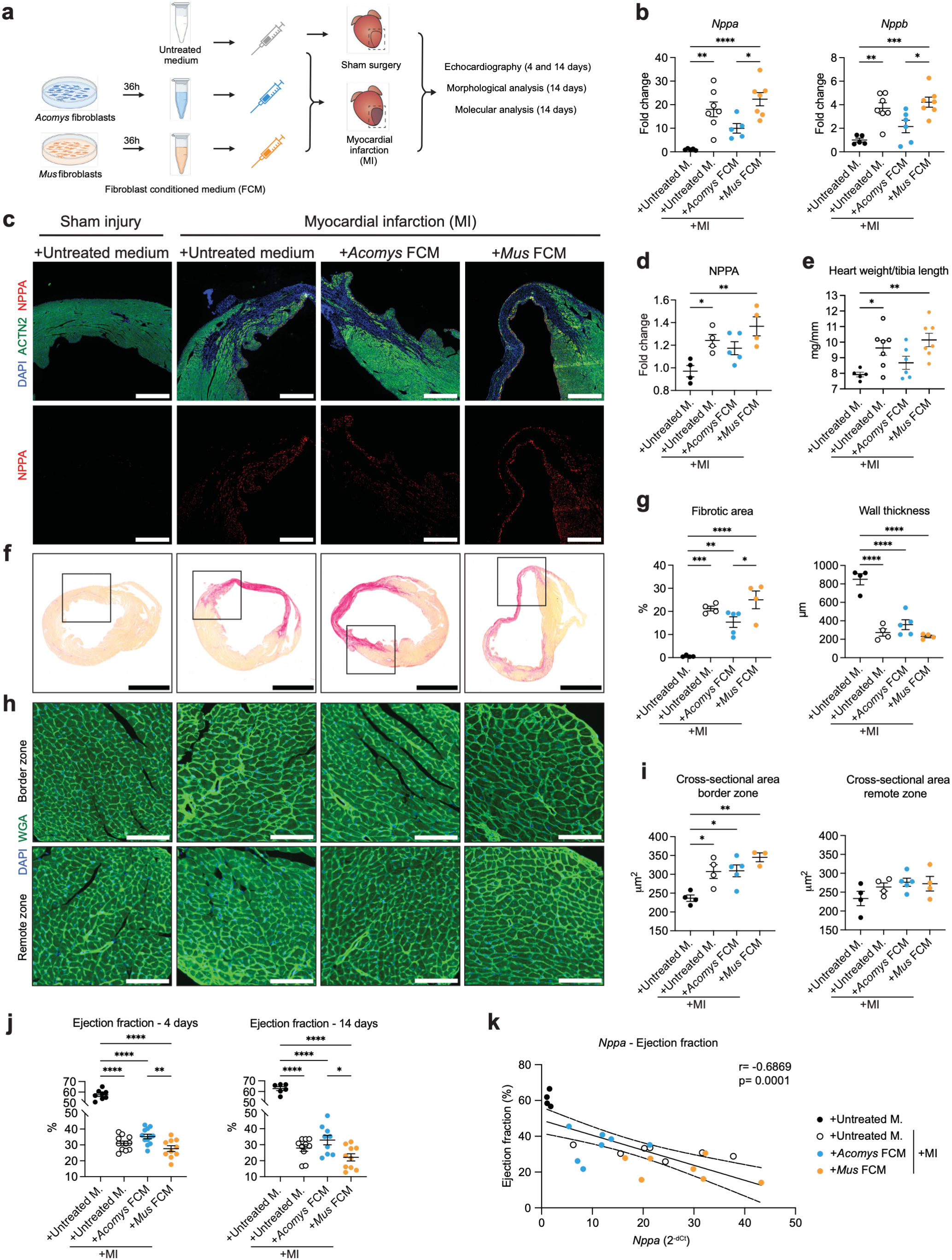
*Acomys* FCM attenuates cardiac stress after MI, while *Mus* FCM promotes pathological remodeling. **a.** Workflow for intramyocardial administration of control medium, *Acomys* or *Mus* FCM immediately after myocardial infarction (MI) or sham surgery. Cardiac function was assessed by echocardiography on days 4 and 14, with histological and molecular analyses on day 14. **b.** Relative *Nppa* and *Nppb* mRNA expression in the injured region on day 14, measured by RT-qPCR, normalized to *Hprt* and *Rpl32*, and expressed relative to the sham control group (*Nppa*: n=5,7,5,7; *Nppb*: n=5,7,6,7). **c.** Representative immunofluorescence staining for ACTN2, NPPA, and DAPI in the injured regions indicated in **f**. Scale bars, 500 µm. **d.** Quantification of NPPA fluorescence intensity of **c** (n=4,4,5,4). **e.** Heart weight normalized to tibia length (HW/TL) on day 14 (n=5,7,6,7). **f.** Representative Picrosirius Red-stained cardiac cross-sections collected 14 days after MI or sham surgery. Boxes indicate the regions shown in **c**. Scale bar 2000 µm. **g.** Picrosirius Red-positive area as a percentage of total cardiac cross-sectional area, and mean scar thickness at day 14 (n=4,4,5,4). **h.** Representative WGA and DAPI staining in injured and remote regions on day 14. Scale bar 100 µm. **i.** Cardiomyocyte cross-sectional area in border (n=4,4,5,3) and remote zones (n=4,4,5,4). The median for each animal is shown. **j.** Left ventricular ejection fraction on day 4 (n=8,11,12,10) and day 14 (n=6,10,9,10). **k.** Spearman correlation between day 14 ejection fraction and *Nppa* expression across experimental groups. Lines indicate linear regression with 95% confidence intervals. Each dot represents one animal. Sample sizes are listed in this group order: sham + untreated medium, MI + untreated medium, MI +*Acomys* FCM, and MI +*Mus* FCM. Data are shown as mean ± SEM. Statistical significance in **b, d, e, g, i,** and **j** was assessed by one-way ANOVA followed by Tukey’s multiple-comparisons test or, for non-normally distributed data, Kruskal-Wallis followed by Dunn’s multiple-comparisons test. *P<0.05; **P<0.01; ***P<0.001; ****P<0.0001.

These molecular differences were accompanied by distinct patterns of structural remodeling. The heart weight-to-tibia length ratio was significantly increased relative to sham in mice receiving untreated medium or *Mus* FCM. In contrast, *Acomys* FCM-treated mice showed the smallest increase in heart weight (**Fig. 4e**), showing that *Acomys* FCM is able to attenuate cardiac remodeling. Picrosirius red staining confirmed fibrosis in all MI groups relative to sham, with a significantly smaller fibrotic area in hearts treated with *Acomys* FCM compared to *Mus* FCM injection (15.4% versus 25.0%), although neither group differed significantly from MI hearts receiving unconditioned medium. Wall thickness in the infarct region was reduced relative to sham in all MI groups. Although wall thickness did not differ significantly among MI groups, it tended to be lower after *Mus* FCM and greater after *Acomys* FCM injection (**Fig. 4f,g and Supplementary Fig. 8b**). In the border zone, but not in the remote myocardium, cardiomyocyte cross-sectional area increased relative to sham in mice subjected to MI, with the largest increase after *Mus* FCM treatment (**Fig. 4h,i**). Molecular and structural differences were accompanied by contrasting functional outcomes. MI reduced ejection fraction (EF) at both 4 and 14 days compared with sham-operated mice, but mice receiving *Acomys* FCM maintained significantly higher EF than those receiving *Mus* FCM at both time points (35.3% versus 27.7% at day 4 and 32.9% versus 22.1% at day 14). The MI control group showed intermediate EF values that did not differ significantly from either FCM-treated group (**Fig. 4j**). Across sham and infarcted hearts, *Nppa* expression was inversely correlated with EF (Spearman’s ρ = −0.69, P = 0.0001), linking molecular and functional readouts (**Fig. 4k**).

Collectively, these findings identify fibroblast-derived signals as modifiers of post-infarction remodeling, extending their contrasting effects *in vitro* to the injured heart. Relative to *Mus* FCM, *Acomys* FCM limited fibrosis and stress response, and preserved cardiac function, revealing a potential mechanism through which the injury responses of the two species may diverge.

### *Acomys* and *Mus* fibroblast secretomes reveal opposing roles in cardiac repair and remodeling

The effects of *Acomys* and *Mus* FCM on cardiomyocyte stress, cell-cycle activity, function and metabolism prompted us to define the proteins that distinguish the two secretomes. *Acomys* and *Mus* FCM were collected after 36h of conditioning and analyzed by mass spectrometry, for which we developed an *Acomys* proteome (**Fig. 5a**). The detected proteins showed similar subcellular localization profiles across species (**Fig. 5b**) while principal component analysis (PCA) clearly separated the two secretomes (**Fig. 5c**). In total, 1018 proteins were detected in *Acomys* FCM and 952 in *Mus* FCM, with 801 of them being shared. Among proteins annotated as secreted, 153 were common to both, whereas 87 were detected only in *Acomys* FCM and 33 only in *Mus* FCM (**Fig. 5d**).

**Figure 5.**
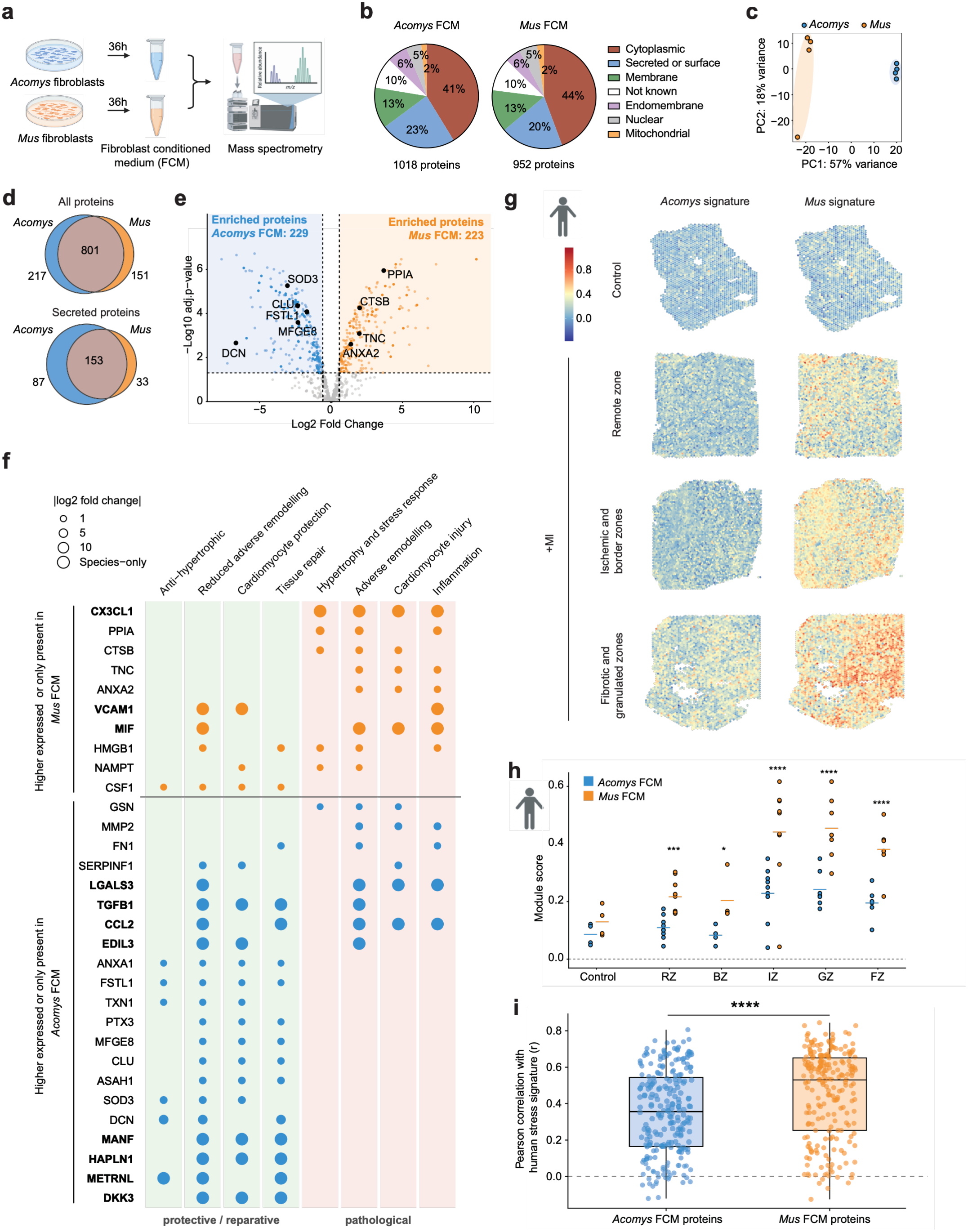
The *Mus* fibroblast secretome signature is enriched in injured mouse and human myocardium. **a.** Workflow for proteomic profiling of *Acomys* and *Mus* FCM. FCM was collected after 36h of incubation and analyzed by mass spectrometry, followed by validation of candidate factors. **b.** Subcellular localization of proteins detected in *Acomys* and *Mus* FCM, classified using UniProt annotations. Numbers indicate the percentage of proteins assigned to each category. **c.** Principal component analysis (PCA) of the *Acomys* and *Mus* secretomes (n=4 per species). **d.** Venn diagrams of shared and species-specific proteins. **e.** Volcano plot of differential protein abundance (|log_2_ fold change| >0.58 -fold change >1.5- and adjusted P<0.05) between the *Acomys* and *Mus* secretomes. Representative enriched proteins are indicated. Darker points indicate secreted proteins. **f.** Dot plot showing literature-supported protective/reparative and pathological actions of proteins enriched or detected exclusively in *Acomys* or *Mus* FCM. Dot size indicates the magnitude of the log₂ fold change. Proteins detected exclusively in one species are highlighted in bold. Only proteins with more than two hits are represented. **g.** Representative human cardiac Visium sections showing the distribution of the *Acomys* and *Mus* signatures across the indicated tissue regions. Identical color scales were used across sections for both signatures and different regions. **h.** Mean *Acomys* and *Mus* signature scores in human control myocardium (n=4) and across tissue regions (remote zone, RZ, n=9; border zone, BZ, n=4; infarct zone, IZ, n=9; granulation zone, GZ, n=7; fibrotic zone, FZ, n=6). Each dot represents one Visium section. **i.** Correlations between the expression of genes encoding the top 250 proteins enriched in *Acomys* or *Mus* FCM and a cardiomyocyte stress signature in GTEx human left ventricular samples. Correlation distributions in **i** were compared by one-sided Wilcoxon rank-sum test. Differences between the *Acomys* and *Mus* signature scores in **h** were assessed using linear mixed-effects models. *P<0.05; **P<0.01; ***P<0.001; ****P<0.0001.

Differential abundance analysis distinguished the two secretomes. *Acomys* FCM was enriched in FSTL1^22,37^, SOD3^38^, MFGE8^39^, CLU^40^, DCN^41^, DKK3^42^, METRNL^43^ and MANF^44^, all proteins with reported roles in restraining hypertrophy and adverse remodeling, supporting cardiomyocyte survival or cell-cycle activity, and coordinating tissue repair. By contrast, *Mus* FCM was enriched in CX3CL1^45^, CTSB^46^, TNC^47^, PPIA^48^ and ANXA2^49^, factors linked to hypertrophic stress, cardiomyocyte injury, inflammation and adverse remodeling. These repertoires are consistent with the responses elicited by the two secretomes, favoring protection and repair in response to the secreted factors coming from activated *Acomys* cardiac fibroblasts and pathological stress in response to factors derived from activated *Mus* cardiac fibroblasts. However, the distinction was not absolute; for example, *Mus*-enriched CSF1 has reported cardioprotective actions by modulating macrophage behavior^50^, whereas *Acomys*-enriched MMP2^51^ has been implicated in cardiac injury and adverse remodeling (**Fig. 5e,f**).

To assess how these species-specific secretome signatures relate to cardiac disease, we mapped the expression of genes encoding the 50 most enriched secreted proteins in each FCM, or their orthologs, across spatial transcriptomic datasets from post-MI *Mus* and human hearts^11,52^. Both signatures showed low expression in sham *Mus* and control human hearts. Following MI, however, the *Mus* signature increased in both species, particularly across the ischemic, granulation, border and fibrotic zones in humans and in the border and infarct zones in *Mus*. Although the *Acomys* signature also increased in these zones, its expression remained significantly lower than that of the *Mus* signature (**Fig. 5g,h** and **Supplementary Fig. 9a-d**). Thus, both signatures were responsive to cardiac injury, with the *Mus* signature predominating in these non-reparative species. Consistent with this, adult non-diagnosed human ventricles with higher levels of stress-associated genes also showed a stronger association with the *Mus*-enriched than the *Acomys*-enriched protein signature (**Fig. 5i**). Together, these observations identify a conserved *Mus*-like molecular program associated with post-infarction remodeling across mouse and human hearts, linking the contrasting secretome profiles to transcriptional responses in injured myocardium.

Collectively, our findings identify fibroblast-derived paracrine signaling as a contributor to divergent cardiomyocyte responses and cardiac repair outcomes. Delivery of the *Acomys* fibroblast secretome to the infarcted *Mus* heart attenuated the stress response, limited fibrosis and preserved cardiac function relative to the *Mus* secretome, indicating that signals from a reparative species can shift a non-reparative host toward a more adaptive injury response. These data support harnessing the secretory program of *Acomys* fibroblasts as a strategy to limit adverse remodeling after myocardial infarction.

## DISCUSSION

In most adult mammals, including humans and *Mus musculus*, the initially adaptive response to MI can progress toward pathological remodeling and, ultimately, heart failure. We previously identified *Acomys* as an exception to this trajectory^9,10^. Here, we investigated whether the *Acomys* and *Mus* fibroblast secretomes contribute to these differences. Beyond depositing the extracellular matrix that stabilizes the injured myocardium, cardiac fibroblasts function as paracrine hubs, releasing cytokines, growth factors and matricellular proteins that regulate neighboring cardiac cells^20^. We show that both species’ secretomes elicit contrasting cardiomyocyte responses *in vitro*: *Acomys* fibroblasts secrete factors that attenuate stress, promote glycolysis, and protect against hypoxia, whereas factors secreted by *Mus* fibroblasts promote stress, hypertrophy, oxidative metabolism and functional impairment. These contrasting effects were recapitulated in injured *Mus* hearts *in vivo*, implicating fibroblast-derived paracrine signals in determining the trajectory of cardiac remodeling. Our findings demonstrate that this paracrine output can shape cardiomyocyte stress, size, metabolism, cell-cycle activity, contractile behavior and survival, highlighting an important contribution of fibroblasts to the balance between adaptive and pathological remodeling.

The contrasting effects of fibroblasts on cardiomyocyte function and survival may be partly explained by their influence on cardiomyocyte metabolism, which we propose links the stress, contractile and hypoxic phenotypes observed *in vitro*. *Mus* FCM increased mitochondrial respiration and reduced glycolytic activity, and these changes coincided with hypertrophy, persistent stress and impaired relaxation. Because growth raises energetic demand, and both contraction and calcium-dependent relaxation require a continuous supply of ATP^53^, the increase in respiration may represent an attempt to meet the demands of hypertrophying cells. Increased respiration alongside delayed relaxation further indicates that greater oxidative capacity is not by itself sufficient to preserve function. Reduced glycolytic activity may further constrain ATP production when oxygen becomes limiting, contributing to the oxidative stress and hypoxic vulnerability we observed. *Acomys* FCM, by contrast, promoted greater glycolytic activity, with preserved contractile behavior and viability under hypoxia, a profile compatible with functional resilience. Metabolic flexibility of this kind accompanies repair in other settings: border zone cardiomyocytes in the regenerating zebrafish heart shift to glycolysis during cell-cycle re-entry before oxidative metabolism is re-established^36^. The responses we observed also echo the metabolic phenotypes reported after MI in *Acomys* and *Mus*^54^, suggesting that fibroblast-derived signals contribute to species-associated metabolic responses to injury.

The induction of sarcomeric and electrophysiological genes, together with increased oxidative capacity, resembles cardiomyocyte maturation, a state associated with reduced proliferative competence and limited regenerative potential^55–57^. Here, these features accompanied hypertrophy and impaired relaxation, indicating that maturation-associated changes do not necessarily translate to improved function. Conversely, the shift toward glycolysis and increased cell-cycle activity after *Acomys* FCM treatment resemble features of repair, although we could not establish a reversal of maturation. The immature baseline of hiPSC-CMs may limit detection of a further shift toward a less mature state, which remains to be tested in more mature cardiomyocytes^58^. Whether a transient, fibroblast-induced shift toward glycolysis can preserve energy supply in border zone cardiomyocytes during acute ischemia is an open question with therapeutic implications.

Our findings also bear on the fibroblast secretome as a potential cell-free approach to cardiac repair. Conditioned medium from stromal cells, cardiac progenitors, or cardiosphere-derived cells has been already shown to exert cardioprotective and angiogenic effects, suggesting that some benefits of cell transplantation may arise from paracrine factors rather than stable engraftment^59,60^. However, conditioned medium is not inherently reparative: its effects depend on the identity and state of the producing cells and the collection conditions^27,61^. For example, while neonatal cardiac fibroblast-derived factors can protect cardiomyocytes during acute ischemia^62^, conditioned medium from activated or diseased fibroblasts can induce hypertrophy^23,24^, compromise viability and impair calcium handling^25,26^. Our comparison extends this principle to fibroblasts from two species that adopt comparable activated phenotypes in culture, yet whose secretomes produce contrasting outcomes after MI. Within the same injured host (*Mus*), which is predisposed to pathological remodeling, *Acomys* FCM resulted in better-preserved function and less fibrosis than *Mus* FCM. Relative to untreated MI mice, cardiac function tended toward improvement with *Acomys* FCM and deterioration with *Mus* FCM, although neither comparison reached statistical significance. These effects were largely absent in uninjured hearts, indicating that the relevant signals act on cells and pathways engaged by ischemia.

Proteomic analysis provides a potential molecular basis for these opposing effects. The *Mus* secretome was enriched in proteins such as CX3CL1^45^, CTSB^46^, TNC^47^, PPIA^48^, and ANXA2^49^ factors implicated in hypertrophic stress, cardiomyocyte injury, inflammation and adverse remodeling. By contrast, the *Acomys* secretome combined proteins like FSTL1^22,37^, SOD3^38^, DKK3^42^, MFGE8^39^, METRNL^43^, MANF^44^, CLU^40^ and DCN^41^, whose reported actions span cardiomyocyte protection, restraint of pathological remodeling and tissue repair. The regenerative activity described for FSTL1 is of particular interest^22,37^, raising the possibility that adult *Acomys* fibroblasts retain features of a secretory program otherwise associated with developmental or neonatal repair.

These repertoires are not uniform. *Mus*-enriched LGALS1 has reported protective and anti-inflammatory activity^63^, whereas *Acomys*-enriched MMP2^51^ is associated with injury and adverse remodeling. Immune mediators such as CSF1^64^, CCL2^65^ and LGALS3^66^ make the same point, since inflammatory activation and its resolution must be coordinated in time to support repair without sustaining damage. MIF further illustrates this context dependence, with reported effects ranging from increased cardiomyocyte apoptosis^67^ and inflammation-driven adverse remodeling^68^ to protection against myocardial ischemia-reperfusion injury^69^. Secretome activity therefore depends on the receiving environment, and combinations of factors at particular relative abundances may elicit responses that individual proteins do not. Independent datasets nonetheless support the relevance of these programs to injury: the *Mus* signature was more strongly associated with cardiac stress in adult human hearts, and more highly expressed in infarct-associated regions of both species, than its *Acomys* counterpart.

Several limitations warrant consideration. The cellular targets of FCM *in vivo* remain unresolved. Although our *in vitro* data implicate direct effects on cardiomyocytes, interactions with endothelial cells, immune cells and resident fibroblasts are also likely to contribute to the *in vivo* phenotype^15^ and may help explain why *Acomys* FCM did not fully reproduce the *Acomys* response. Which components of the secretome mediate these effects is equally open, since soluble mediators, extracellular vesicles and matrix-associated proteins were not separated. Finally, it remains unclear whether the *Acomys* fibroblast program reflects a stable, cell-intrinsic species difference or a state that could also be induced in *Mus* fibroblasts. This distinction matters, because an inducible program would open therapeutic avenues based on fibroblast reprogramming rather than delivery of exogenous fibroblast-derived factors.

Together, our findings indicate that cardiac repair is shaped not only by cell-intrinsic properties of cardiomyocytes but also by the paracrine signals they receive from neighboring cells. The comparison between *Acomys* and *Mus* identifies species-specific fibroblast secretomes that differentially shape cardiomyocyte stress, metabolism, cell-cycle activity, contractile function and survival, and shows that these signals can influence remodeling in a non-reparative host. Reconstituting the balance of factors released in a repair-permissive setting may therefore offer a cell-free strategy for limiting pathological remodeling after ischemic injury.

## METHODS

### Animals

Animal experiments followed governmental and European guidelines and protocols approved by the Animal Welfare Committee of the Royal Netherlands Academy of Arts and Sciences (KNAW) and the ethics committee of the Hubrecht Institute (Utrecht, license numbers AVD8010020187144 and AVD80100202418258). Pathogen-free male C57BL/6N *Mus musculus* (7-9 weeks old, Charles River Laboratories) and in-house-bred male *Acomys spp. (*7-9 weeks old) were housed in static individually ventilated cages in groups of 2-4 and 2-8, respectively. *Mus* cages (IVCs; Tecniplast, #GM500) contained corncob bedding (Rehofix, #MK1500) and *Acomys* cages (IVCs; Tecniplast, #GR1800DD) contained powdered cellulose pellets (ARBOCEL). Animals received autoclaved water and chow *ad libitum* (Mus, high-nutrient RM3; *Acomys,* low-nutrient, low-protein RM1; Special Diets Services) and were kept in temperature-controlled rooms on a 12-h light/12-h dark cycle^70^.

#### Myocardial infarction (MI)

Adult *Mus* and *Acomys* underwent permanent left anterior descending coronary artery (LAD) ligation^9^. *Mus* received subcutaneous buprenorphine (0.1 mg/kg) ≥30 min before surgery as analgesia. *Mus* were anesthetized by intraperitoneal injection of fentanyl (50 μg/kg), midazolam (5 mg/kg) and dexmedetomidine (125 μg/kg). For *Acomys*, anesthesia consisted of fentanyl (11 μg/kg), midazolam (1.1 mg/kg), and dexmedetomidine (27.3 μg/kg) and depth was assessed by toe-pinch reflex. Mice were placed on a 39 °C heating plate, given Bepanthen eye ointment, intubated and ventilated using a UNO Microventilator UMV-03 (Uno BV) under 1-2% isoflurane. After shaving and disinfecting the thorax with Betadine and sterile phosphate-buffered saline (PBS), the heart was exposed aseptically through the left third intercostal space. The pericardium was opened longitudinally and a 7-0 silk suture was placed around the LAD to permanently occlude coronary blood flow. Successful ligation was confirmed by blanching of the anterior ventricular wall. Sham-operated animals underwent the same surgical procedure omitting the LAD ligation. When necessary, 30 μl total untreated or conditioned medium (containing 1.5 μg of total protein) was injected below the ligation site with a Hamilton needle at two or three sites when possible. The rib cage and skin were closed with 5-0 silk. Then, anesthesia was reversed with intraperitoneal atipamezole (5 mg/kg) in *Mus,* and with atipamezole (7.8 mg/kg), flumazenil (625 μg/kg) and naloxone (62.5 μg/kg) in *Acomys.* After extubation, mice received 100% oxygen by nose cone until spontaneous breathing resumed and recovered on a 40 °C heating mat. *Mus* received subcutaneous buprenorphine (0.15 mg/kg) 6 h after the initial dose and again the next morning, plus oral buprenorphine in nutritional gel during postoperative care. *Acomys* received subcutaneous metamizol (125 mg/kg) immediately after surgery, and buprenorphine the next morning only when needed.

#### Transthoracic echocardiography

To assess cardiac function, two-dimensional *echocardiography* was performed under 1.5-2.0% isoflurane with a Vevo F2 system and a 30-MHz UHF56x transducer (FUJIFILM VisualSonics). M-mode measurements of left ventricular internal diameter, free-wall thickness and interventricular septal thickness in systole and diastole were obtained from parasternal long- and short-axis views at papillary muscle level and averaged over four cycles. Functional and morphological parameters were calculated using Vevo LAB image-analysis software.

#### Tissue collection

Mice were anesthetized with 5% isoflurane and euthanized by cervical dislocation. The thorax was opened to expose the heart and the right atrium was incised. For RNA isolation in the conditioned medium experiment, hearts were weighed, dissected into infarcted and remote regions and snap-frozen in liquid nitrogen. Tibia length was measured to normalize heart weight. For histology, hearts were perfused with PBS. Alternatively, for interspecies NPPA comparison, hearts were perfused through the left ventricle with 5-10 mL of cold buffer, excised and rinsed in the same buffer. This buffer consists of 130 mM NaCl, 5 mM KCl, 0.5 mM NaH₂PO₄, 10 mM HEPES, 10 mM glucose, 20 mM 2,3-butanedione monoxime (Sigma, #31550), 0.1 mM blebbistatin (Sigma, #B0560), 10 mM taurine and 5 mM EDTA, adjusted to pH 7.8.

### Fibroblast culturing

#### Collection

Adult *Mus* and *Acomys* hearts were collected after isoflurane anesthesia and cervical dislocation and perfused through the left ventricle with 10 mL of ice-cold buffer (130 mM NaCl, 5 mM KCl, 0.5 mM NaH₂PO₄, 10 mM HEPES and 10 mM glucose, pH 7.8). Hearts were excised, minced with scissors and digested separately in a gentleMACS Dissociator for 25 min at 37 °C in 5 mL of fresh DMEM with GlutaMAX (Thermo Fisher #31966021), 0.25% trypsin without EDTA (Gibco #15090046), 1 mg/mL collagenase IV (Sigma-Aldrich #C4-28), 0.5 mg/mL collagenase/dispase (Roche #10269638001), 40 U/mL DNase I (Worthington #LK03172) and 10 mM HEPES (Gibco #15630-056). Suspensions were triturated, passed through a 70-μm strainer and mixed with ice-cold DMEM with GlutaMAX and 10% fetal bovine serum (FBS). Cells were centrifuged twice (300 ×g, 5 min), resuspended in fibroblast growth medium (below) and plated in fibronectin-coated 12-well plates (one heart per well). The medium was replaced the next day.

#### Immortalization

Following the first passage, fibroblasts were seeded in six-well plates coated with 1 µg/mL fibronectin (Corning #CLS356008). At 70-80% confluence, each well received 900 µL of growth medium with 8 µg/mL protamine sulfate (Sigma-Aldrich P4505-1G) and 100 µL of SV40 large T antigen lentivirus (∼100 viral genomes per cell, VectorBuilder #VB900167-2578vum without GFP or #VB900088-2955hqy with a GFP reporter). Medium was replaced after 24 h. At 72 h, selection began with 1 µg/mL puromycin dihydrochloride (Gibco #A1113803) for at least 5 days.

#### Culturing

Immortalized cardiac fibroblasts were cultured with fibroblast growth medium. This medium comprised DMEM with glucose and sodium pyruvate (Thermo Fisher #11995065), 10% FBS and 1% penicillin-streptomycin. For passaging, cells were washed with PBS, incubated with 5.5× TrypLE (1:1 dilution with Thermo Fisher 1× TrypLE Express #12605010 and 10x TrypLE Select #A1217701, 5-10 min at 37 °C), quenched with growth medium, centrifuged (300 ×g, 5 min) and replated in fresh medium.

### Imaging of *in vivo* samples

#### Sample processing

For interspecies NPPA analysis, hearts were fixed overnight in 2% formaldehyde at 4 °C, washed three times in PBS, embedded in optimal cutting temperature (OCT), frozen on dry ice and stored at −20 °C. Then, transverse sections (8 µm) were cut on a CryoStar NX70 (Thermo Fisher). Conditioned medium-treated hearts were fixed in 4% formalin at RT, paraffin-embedded and sectioned at 4 µm. Fibrosis was quantified from Picrosirius Red-stained sections.

#### Immunostaining of cryosections

Sections were thawed for 30 min at RT, boiled in EDTA buffer for 20 min for antigen retrieval, permeabilized in 0.1% Triton X-100 in PBS for 30 min, washed in PBS and blocked for 1 h at RT in PBS with 1% bovine serum albumin (BSA) and 10% goat serum. Primary antibodies were diluted in PBS containing 1% BSA and 5% goat serum and incubated overnight at 4 °C. After three 10-min washes in PBS with 0.1% Tween-20, sections received secondary antibodies and DAPI for 2 h at RT in the dark, were washed twice in PBS with 0.1% Tween-20 and once in PBS, and mounted in Mowiol. Antibodies and dilutions are listed in **Supplementary Table 1**.

#### Immunostaining of paraffin sections

Sections were deparaffinized in xylene (two 5-min incubations), rehydrated through graded ethanol into demineralized water and boiled in EDTA buffer for 20 min. Sections were blocked and permeabilized for 1 h at RT in PBS with 1% BSA and 0.1% Triton X-100, and then incubated with primary antibodies in blocking buffer overnight at 4 °C. After three 15-min PBS washes, secondary antibodies and DAPI were applied for 1 h at RT in the dark. Sections were washed three times in PBS, mounted in Mowiol and dried in the dark. Where indicated, FITC-conjugated wheat germ agglutinin (WGA; Merck, L4895) 100 μg/mL was included to visualize the cardiomyocyte sarcolemma. Antibodies and dilutions are listed in **Supplementary Table 1**.

#### Image acquisition and processing

Fluorescence images were acquired using an Olympus SLIDEVIEW VS200. Linear adjustments to brightness, contrast or color were applied to the entire image using Fiji/ImageJ (version 2.18.0/1.54p) and were kept identical across all conditions within the same experiment.

#### WGA quantification

WGA-labeled cardiomyocytes were segmented with a custom-trained Cellpose model (2.2.2). Border-truncated cells and debris were manually excluded. Masks were imported into Fiji/ImageJ as regions of interest and measured in μm². Measurements across fields were pooled to obtain the median cardiomyocyte area per independent biological replicate.

#### NPPA quantification

Infarcts were manually delineated by the absence of cardiac troponin staining. A custom Fiji/ImageJ script (2.18.0/1.54p, Java 21.0.7) selected border (<500 µm) and remote zones. Mean NPPA fluorescence intensity was measured in each zone, background intensity was subtracted, and border-zone-to-remote-zone ratios were calculated. For sham hearts, the injection region of the left ventricle and a corresponding remote region were selected.

### Imaging of *in vitro* samples

#### Immunostaining

hiPSC-CMs were cultured in 18-well µ-Slides (Ibidi, #81816) and fixed with 4% paraformaldehyde for 30 min at RT. Following three washes with PBS, cells were permeabilized with 0.1% Triton X-100 in PBS for 8 min and blocked with 4% goat serum in PBS for 1 h at RT. Primary antibodies were diluted in 4% goat serum and incubated overnight at 4 °C. Cells were subsequently washed three times with PBS containing 0.05% Tween-20 and incubated with the corresponding secondary antibodies and DAPI for 1 h at RT in the dark. Afterward, three additional washes with PBS containing 0.05% Tween-20 and one wash with water were performed. Images were acquired using a Leica TCS SPE confocal microscope. Linear adjustments to brightness, contrast or color were applied to the entire image using Fiji/ImageJ (version 2.18.0/1.54p) and were kept identical across all conditions within the same experiment. Antibodies and dilutions are listed in **Supplementary Table 1**.

#### Proliferation analysis

hiPSC-CMs received the corresponding medium and 10 µM EdU for 24 h and were collected as above. EdU was detected with the Click-iT EdU Alexa Fluor 647 kit (Thermo Fisher #C10340) according to the manufacturer’s instructions. EdU- and Ki67-positive nuclei in cTnT-positive cells were quantified in QuPath (0.4.3) using identical settings across conditions within each experiment.

#### Cardiomyocyte area

The area of 5 randomly selected cTnT-positive hiPSC-CMs per image was measured manually using QuPath software (version 0.4.3).

#### Cell death analysis

hiPSC-CMs were washed three times in Dulbecco’s PBS (DPBS), permeabilized in 0.1% Triton X-100 in DPBS for 8 min at RT and incubated on ice for 2 min in prechilled 0.1% Triton X-100 and 0.1% sodium citrate in distilled water. After two 5-min DPBS washes, TUNEL reaction mixture (In Situ Cell Death Detection Kit, TMR Red, Roche #12156792910) was applied for 1 h at 37 °C in a humidified chamber in the dark. Cells were blocked with 4% goat serum for 1 h before immunostaining. TMR-positive nuclei in cTnT-positive cells were quantified in QuPath (0.4.3) using identical settings across conditions within each experiment.

### Culturing hiPSCs

Human induced pluripotent stem cells (hiPSCs, ATCC #BYS0112, healthy 31-year-old White male donor) were maintained on Geltrex (Gibco #A1413302) in Essential 8 Medium (Gibco #A1517001), which was replaced daily. At 80-100% confluence, cells were dissociated with 1x TrypLE Express (Gibco #12605010, 5 min at 37 °C), collected in 4 mL of Essential 8 with 2 μM thiazovivin (Sigma-Aldrich #420220), centrifuged 300 × g, 4 min and seeded at 15,000 cells/cm² in the same medium. The following day, the medium was replaced with Essential 8 Medium without thiazovivin.

### hiPSC-CM differentiation

Directed cardiac differentiation was initiated when hiPSC cultures reached 80-90% confluency (day 0). Cells were cultured in differentiation medium: RPMI 1640 containing GlutaMAX and HEPES (Gibco, #72400-021), supplemented with 0.5 mg/mL human recombinant albumin (Sigma-Aldrich, #A9731), 0.2 mg/mL L-ascorbic acid 2-phosphate (Sigma-Aldrich, #A8960); and supplemented with 4 μM CHIR99021 (Sigma-Aldrich, #361559). After 48 h (day 2), the medium was replaced with the same basal differentiation medium supplemented with 5 μM IWP2 (Sigma-Aldrich, #681671) instead of CHIR99021. On days 4 and 6, differentiation medium was replaced without modulators. From day 8, cells received RPMI 1640 with GlutaMAX, HEPES and serum-free B-27 (50× stock, Gibco #17504001). From day 11, cells underwent four days of metabolic selection in glucose- and glutamine-free RPMI 1640 (Biological Industries #01-101-1A) with serum-free B-27 and lactate/HEPES (Chemcruz SC-301818A, Sigma-Aldrich H0887). Following selection, cells were returned to RPMI 1640 containing GlutaMAX, HEPES and serum-free B-27. On day 15, hiPSC-derived cardiomyocytes (hiPSC-CMs) were dissociated with 10× TrypLE Select without phenol red (Gibco #A1217703) and replated 1:10 in RPMI 1640 with GlutaMAX, HEPES, serum-free B-27, 2 μM thiazovivin, 10% KnockOut Serum Replacement (Gibco #10828028) and 0.5% penicillin-streptomycin. The next day, expansion was initiated with 2 μM CHIR99021 in maintenance medium for four days. Cells were subsequently maintained in RPMI 1640 with GlutaMAX, HEPES, serum-free B-27 and 0.5% penicillin-streptomycin, changed every 3-4 days. Purity was assessed by cardiac troponin T positivity.

### Direct fibroblast-cardiomyocyte co-culture

25000 hiPSC-CMs were seeded per well in 24-well plates sequentially coated with human fibronectin (R&D systems, CLS356008-1EA) and Geltrex (Gibco #A1413302). After 7 days, an equal number of immortalized cardiac fibroblasts (25000 cells per well) from either *Mus* or *Acomys* was added directly to the cardiomyocyte cultures, establishing a 1:1 fibroblast-to-cardiomyocyte seeding ratio. Cells were co-cultured for 24 h before analysis.

### Conditioned medium collection and treatment

#### Conditioned medium processing for hiPSC-CMs or EHM treatment

*Mus* and *Acomys* fibroblasts were cultured for 36h in RPMI 1640 with GlutaMAX and HEPES (Gibco #72400-021), 1X B-27 (Thermo Fisher #17504044) and 0.5% penicillin-streptomycin for hiPSC-CM treatment, or in EHM medium for EHM treatment. Simultaneous batches were cultured with incremental seeding densities to ensure that media could be retrieved from equal-confluency *Mus* and *Acomys* fibroblasts. Basal medium that had not been exposed to cells was used as the control. Conditioned media were centrifuged at 300 ×*g* for 5 min and passed through a 0.45-μm filter. hiPSC-CMs were treated for 24 h or at 48 h intervals over 14 days. EHMs were treated daily for 18 days.

#### Conditioned medium processing for mass spectrometry and intracardiac injection

Fibroblasts were cultured for 36h in phenol red-free RPMI (Thermo Fisher #32404014). Filtrates prepared as above were used for mass spectrometry. For injection, filtrates were concentrated approximately fivefold at 4,000 ×g for 30 min using 3-kDa Amicon Ultra filters (Merck UFC900308). The final protein concentration was approximately 50 μg/mL, as determined by the Bradford assay. Intracardiac injections of the obtained medium were administered when necessary.

### Hypoxia

hiPSC-CMs were incubated at 5% O₂ for 1 or 14 days (New Brunswick Galaxy 170R CO₂ incubator) in 18-well µ-Slides (Ibidi #81816). Medium was replaced every 48 h during the 14-day treatment and cells were fixed subsequently.

### qPCR

Total RNA from mouse left ventricles and hiPSC-CMs was isolated using TRIzol (Thermo Fisher #15596026). RNA (200-500 ng) was reverse-transcribed with iScript (Bio-Rad #1708891), and qPCR was performed with iQ SYBR Green Supermix (Bio-Rad #170-8884) on a CFX96 or CFX384 system (Bio-Rad). Expression was normalized to *RPL32* and *GUSB* in hiPSC-CMs and to *Rpl32* and Hprt in *Mus* hearts. Primers are listed in **Supplementary Table 2**.

### RNA-seq

Total RNA from hiPSC-CMs was isolated using the NucleoSpin RNA kit (Macherey-Nagel #740955) following the manufacturer’s instructions, including on-column DNase I digestion. RNA was quantified by Qubit and assessed on an Agilent Bioanalyzer (RNA integrity number ≥8). For each sample that met the quality criteria, 50 µL of RNA at 10 ng/µL (500 ng total) was submitted to the Utrecht Sequencing Facility (USEQ; Utrecht, the Netherlands) for library preparation and sequencing. Poly(A)-enriched, strand-specific libraries were prepared with the Illumina TruSeq Stranded mRNA Library Prep kit (Illumina) according to the manufacturer’s protocol. Libraries were sequenced on an Illumina NextSeq 2000 (100-cycle kit, paired-end 2 × 50 bp, mean 45 million reads per sample). Differential expression thresholds were adjusted P < 0.05 and absolute |log₂ fold change| >0.58. Gene set enrichment analysis used MSigDB Hallmark sets.

### GTEx analysis

Adult bulk RNA-sequencing data from human left ventricular tissue and sample metadata were obtained from the GTEx Portal (V8 release; gtexportal.org 31st July 2024). Gene expression across samples was correlated with a cardiomyocyte stress signature comprising *NPPA, NPPB, ACTA1, MYH7, ANKRD1, XIRP1,* XIRP2 and *DES.* Correlation coefficients were ranked and extracted for the top 200 genes upregulated in hiPSC-CMs by each FCM and for genes encoding the top 250 proteins enriched in each FCM. *Mus* and *Acomys* correlation distributions were compared in R (4.5.1) using a one-sided Wilcoxon rank-sum test with continuity correction.

### Flow cytometry

Approximately 1 × 10⁶ hiPSC-CMs were pelleted (300 ×g, 4 min), washed in DPBS (Gibco #14190094), fixed in 1 mL ice-cold 70% ethanol while vortexing and pelleted again (300 ×g, 4 min). Cells were then permeabilized for 10 min at 4 °C in PBS with 5% FBS, 1% BSA (Sigma-Aldrich #A9647) and 0.5% Triton X-100 (Sigma-Aldrich #93443). Afterward, cells were incubated with a cardiac troponin T antibody (Abcam, #ab45932; 1:2000) for 1 h at 4 °C, washed twice and incubated with an Alexa Fluor 488 anti-rabbit secondary antibody (Thermo Fisher Scientific, #A-21206; 1:4000) for and DAPI (1:10000) 30 min at RT. After two washes, cells were resuspended in DPBS and analyzed on a BD LSRFortessa X-20. The cTnT-positive fraction indicated purity and forward-scatter area served as a proxy for size.

### 2D contractility analysis

hiPSC-CMs were seeded at 25000 cells per well in 24-well plates. Treatment with control medium or *Acomys* or *Mus* FCM was applied one week later. Regions containing approximately 1-5 spontaneously beating cells were recorded immediately before treatment and 3, 7 and 14 days after treatment using a Leica THUNDER Imager Cell and analyzed with custom Python scripts. Beating was quantified as 1 minus Pearson correlation to a manually selected relaxed-state reference frame, and baseline corrected (subtracting polynomial-fitted rolling minimum) for display and contraction/relaxation times. Peaks were identified in Savitzky-Golay-smoothed traces with SciPy’s find_peaks(). Peak duration was determined as width at half-max, contractions per minute as 1 /interpeak time, and contraction and relaxation times as time from onset (5% of max) to max and back to 5%, respectively. The proportion of samples with irregular beating was manually determined.

### EHM tissues

#### EHM tissue generation

Engineered human myocardium (EHM) tissues were generated as previously described^34,35^. Briefly, hiPSC-derived cardiomyocytes with a purity above 90% were combined with human foreskin fibroblasts (HFF-1; ATCC, #SCRC-1041) at a 70:30 ratio. The cell mixture was resuspended in type I collagen (Collagen Solutions, #FS22024) diluted in 2× RPMI (Thermo Fisher Scientific, #51800-035). Subsequently, 185 μL of the cell-collagen mixture was cast into each well of an EHM multi-well plate (myrPlate-TM5; myriamed GmbH) and incubated for 45 min at 37 °C. EHM medium freshly supplemented with TGF-β1 (PeproTech, #AF-100-21C) was then added and replaced daily during the first three days. Thereafter, tissues were maintained with daily changes of EHM medium without TGF-β1 for the remainder of the experiment.

#### Contraction analysis

EHM tissue contractile function was assessed at 37 °C by video-optical analysis of tissue-mediated pole bending in the myrPlate-TM5 culture format. Spontaneous contractions were recorded for at least 2 min at 50 frames per second at the indicated time points using a myrImager prototype (myriamed GmbH). Percentage pole bending was used as a surrogate measure of contraction force (F). Contraction and relaxation times were determined between 20% and 80% of peak contraction and between 20% and 80% of relaxation, respectively. Contraction and relaxation velocities were reported as the maximum and minimum dF/dt, respectively.

### Seahorse assays

hiPSC-CMs were seeded at a density of 15,000 cells per well in Seahorse XF24 cell-culture microplates (Agilent, #100777-004). The tests were performed 7 days after seeding on an XFe24 (Agilent #420017). For the XF Cell Mito Stress Test, cells were incubated in Seahorse XF Base Medium (Agilent, #102353-100) supplemented with 10 mM glucose, 1 mM pyruvate and 2 mM glutamine 30 minutes before the test. The test consisted of sequential treatments with 1 μM oligomycin, 1 μM FCCP and 2.5 μM rotenone/antimycin A. For the XF Glycolysis Stress Test, cells were incubated with Seahorse XF Base Medium supplemented with 2 mM glutamine 30 minutes before the test. Measurements were acquired after sequential treatment with 11 mM glucose, 1 μM oligomycin and 50 mM 2-deoxy-D-glucose. Data were analyzed in Seahorse Wave and normalized to cell number using the CyQUANT Cell Proliferation Assay (Thermo Fisher #C7026) according to the manufacturer’s instructions.

### CoCl_2_ treatment and reactive oxygen species (ROS) quantification

hiPSC-CMs were treated with 100 μM CoCl₂ or vehicle for 36h. Cells were subsequently incubated with 10 μM 2′,7′-dichlorodihydrofluorescein diacetate (H₂DCFDA; Invitrogen, #D399) for 30 min at 37 °C in the dark. After incubation, cells were washed three times with DPBS, returned to fresh medium and imaged 30 min after staining. In ImageJ, images were converted to grayscale and background fluorescence subtracted. Mean fluorescence per cell region of interest was normalized to the corresponding control.

### Mass spectrometry

#### Sample preparation

Sample preparation was performed using an optimized suspension trapping S-Trap method, as described previously^71^. Briefly, concentrated samples were lysed in 5% SDS buffer, sonicated, reduced with 5 mM TCEP, and alkylated with 20 mM chloroacetamide. After acidification with 10% trifluoroacetic acid and addition of wash buffer, proteins were captured on S-Trap microcolumns (ProtiFi, NY, United States) by centrifugation (4,000 × g, 30 s) and washed four times. Proteins were digested with 1 μg trypsin in TEAB buffer at 47 °C for 2 h. Peptides were sequentially eluted with 40 μL each of 50 mM TEAB, 0.2% formic acid, and 50% acetonitrile. The combined eluates were vacuum-dried and stored at −20 °C until LC-MS analysis.

#### Data-independent acquisition of proteome data

Peptides were resuspended in 2% formic acid and analyzed on an Orbitrap Exploris 480 mass spectrometer (Thermo Fisher Scientific) coupled to an UltiMate 3000 LC system (Thermo Fisher Scientific). The LC system was equipped with a PepMap™ Neo 100 Å C18 trap cartridge, with 5 μm particle size and 300 μm × 5 mm dimensions (Thermo Fisher Scientific), and an in-house-packed analytical column packed with ReproSil-Pur 120 Å C18-AQ, 1.9 μm particles, 75 μm × 50 cm, with an integrated emitter; bulk media were obtained from Dr. Maisch. Samples were loaded in solvent A, consisting of 0.1% formic acid in water, at a flow rate of 30 μL/min. Peptides were separated using a 90 min LC gradient at a flow rate of 300 nL/min. Solvent B consisted of 0.1% formic acid in 80% acetonitrile and 20% water. The peptide gradient was as follows: 4% B for 1 min, 4-11% B for 3 min, 11-30% B for 58 min, 30-44% B for 5 min, 44-55% B for 5 min, 55-99% B for 3 min, 99% B for 5 min, followed by equilibration at 4% B for 10 min. The mass spectrometer was operated in data-independent acquisition (DIA) mode. MS1 scans were acquired at a resolution of 120,000 over an m/z range of 350-2,000. The DIA precursor mass range covered m/z 200-2,000 using variable isolation windows. Fragment ions were detected in the Orbitrap at a resolution of 30,000, with stepped HCD collision energies of 27%, 30%, and 33%. The AGC target was set to 3000%, and the maximum injection time mode was set to auto for MS/MS acquisition.

#### DIA data processing

Spectra were extracted from the DIA data using DIA-NN 2.0 Academia^72^ in library-free mode, with the deep learning option enabled. The precursor false discovery rate was set to 1%. Enzyme specificity was set to Trypsin/P, allowing a maximum of two missed cleavages. The following modifications were enabled: cysteine carbamidomethylation, methionine oxidation, and protein N-terminal acetylation. The maximum number of variable modifications was set to 1. The MS2 mass accuracy was set to 12 ppm, and the MS1 mass accuracy was set to 5 ppm. All other DIA-NN settings were kept at their default values. Database searches were performed using species-specific protein sequence databases. For *Mus* samples, the reviewed UniProt *Mus* musculus database was used (taxonomy ID: 10090; version: September 2025). For *Acomys* samples, an in-house protein database was generated based on the predicted sequences from the genome sequenced by Nguyen et al.^73^ and used for database searching. The DIA-NN main report was filtered to remove contaminants and then used for downstream analysis.

### Visium dataset analysis

#### Mouse

Cardiac Visium data (GEO GSE214611)^11^ from sham and day 3 or 7 post-MI hearts were analyzed in R (4.5.1) with Seurat (5.5.1). After quality control, samples were normalized with SCTransform and integrated by anchor-based reciprocal PCA workflow. PCA, UMAP and shared nearest-neighbor clustering were subsequently performed at a resolution of 0.5. FindAllMarkers (Spatial assay) and spatial distributions were used to assign clusters to remote, border or infarct zones. Genes encoding the top 50 secreted proteins enriched in each FCM were scored per spot with AddModuleScore. Scores were averaged by region within each heart and compared between signatures using a linear mixed-effects model.

#### Human

27 cardiac Visium sections (Zenodo 6578047)^52^ were imported from .h5ad files as SingleCellExperiment objects in R (4.5.1), retaining expression, coordinates and annotations. Samples were classified as control (CTRL), remote zone (RZ), border zone (BZ), infarct zone (IZ), granulation zone (GZ) or fibrotic zone (FZ). Human genes encoding the top 50 proteins enriched in each FCM were matched to the dataset and scored per spot. Color scales were held constant across sections for each signature or gene. Scores were averaged across eligible spots per section. Differences between the *Acomys* and *Mus* signatures were evaluated using a linear mixed-effects model.

### Statistical analysis

Data are presented as mean ± standard error of the mean (SEM) and were analyzed using GraphPad Prism 11.0.0. Outliers were identified by robust regression and outlier removal (ROUT) (Q = 1%) and excluded. Normality was assessed by Shapiro-Wilk test. Comparisons among at least three groups used ordinary one-way ANOVA with Tukey’s test or, for non-normal data, Kruskal-Wallis with Dunn’s test. Fig. 2f,h, Fig. 3i and Supplementary Fig. 6d used ordinary two-way ANOVA with Tukey’s test. Differences were considered statistically significant at P<0.05.

Associations between cardiac function and gene expression were evaluated using measurements obtained from the same individual animals. Ejection fraction was correlated with relative gene-expression values calculated as 2^−Δ*Ct*^. Correlations were assessed using Spearman rank correlation with P<0.05 considered statistically significant.

## ACKNOWLEDGMENTS

We thank the van Rooij lab members for helpful discussions; Miranda H. van Triest and Sira Gevers for their help with the Seahorse assays; and Dimitri Fabrèges from the Facility for Data Analysis and Quantification (FDAQ) of the Hubrecht Institute for helping develop quantitative pipelines for immunofluorescent images. We also acknowledge the FACS facility of the Hubrecht Institute for assistance with setting up the FACS experiments; Jeroen Korving for his help with histology; Danielle Versteeg for her help with the animal surgeries; and the animal facility of the Hubrecht Institute for animal care. Finally, we thank the Utrecht Sequencing Facility (USEQ) for providing sequencing services and data.

## FUNDING

This research was financially supported by the Summit Program ‘DRIVE-RM’, funded by the Dutch Research Council (NWO) (grant number SUMMIT.1.027; Grant ID: https://doi.org/10.61686/UNMCB06049) (E.v.R.). Additionally, this work has been funded by the “Reanima” European Union’s Horizon 2020 research and innovation program under the grant agreement No. 874764 (E.v.R.), and by a fellowship from “la Caixa” Foundation (ID 100010434 - LCF/BQ/EU23/1201005) (A.C.M.). This publication is part of the Gravitation Program Materials Driven Regeneration (MDR), project number 024.003.013, funded by the Dutch Research Council (NWO) under grant ID https://doi.org/10.61686/OUFSK90156 (E.v.R.). This study has been funded by the Dutch Organisation for knowledge and innovation in health, healthcare and well-being (ZonMw): 09120252510112 (project PRIME) (E.v.R.). This work was supported by the Dutch Heart Foundation (Hartstichting) through a Senior Scientist Dekker grant to T.K. (project number 03-004-2025-0187). USEQ is subsidized by the University Medical Center Utrecht and The Netherlands X-omics Initiative (NWO project 184.034.019).

## AUTHOR CONTRIBUTIONS

Conceptualization: A.C.M., T.K. and E.v.R. Investigation: A.C.M., C.A., I.P., S.d.J., H.d.R., K.v.A., F.W., and T.K. Resources: A.C.M., S.J.H., S.d.J., M.W., J.M.K., F.W., H.v.d.T., K.E.S., and T.K. Data analysis: A.C.M., I.P., C.J.B., S.G.I., K.v.A., and F.W. Funding acquisition: E.v.R., T.K., and A.C.M. Writing - original draft: A.C.M., T.K. and E.v.R. Writing - review and editing: all authors.

## COMPETING INTERESTS

E.v.R. is Chief Scientific Officer of Phlox Therapeutics and Chief Executive Officer of Revier Therapeutics. These activities are unrelated to the current study. All other authors declare that they have no competing interests.

## Notes

### Competing Interest Statement

The authors have declared no competing interest.

