## Supplementary data for "Mouse (*Mus*) and spiny mouse (*Acomys*) fibroblast secretomes define distinct trajectories of cardiac remodeling and repair"

### Supplementary Figure 1

**a**

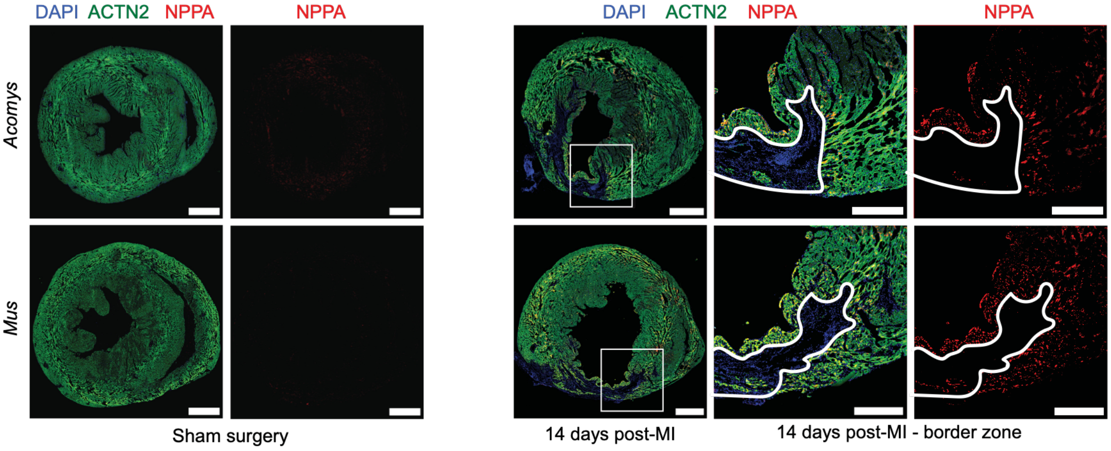

**Supplementary Figure 1. NPPA expression remains lower in *Acomys* hearts 14 days after MI.**

**a.** Representative immunofluorescence staining for NPPA, ACTN2, and DAPI in *Acomys* and *Mus* hearts 14 days after sham surgery (left) or myocardial infarction (MI) (right). Boxed regions represent the border zone. Scale bars, 1000 µm (overview), and 500 µm (magnified pictures).

### Supplementary Figure 2

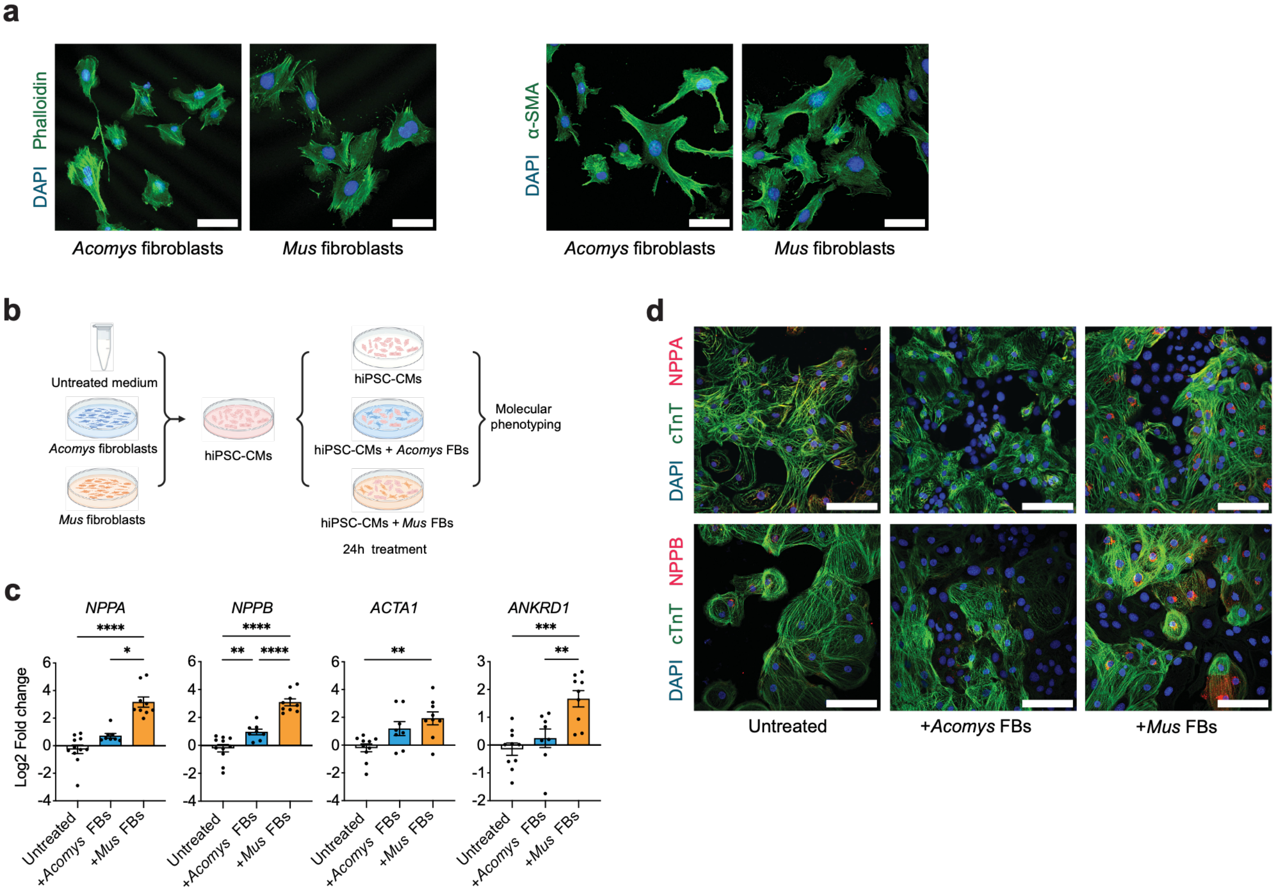

**Supplementary Figure 2. Co-culturing *Acomys* and *Mus* fibroblast with cardiomyocytes differentially regulates the stress response.**

**a.** Representative phalloidin staining for F-actin and immunostaining for α-SMA and DAPI in *Acomys* and *Mus* fibroblasts. Scale bars, 100 µm. **b.** Workflow for directly co-culturing hiPSC-CMs with *Acomys* or *Mus* cardiac fibroblasts for 1 day. **c.** Relative $log_2$ fold change mRNA expression of the indicated cardiomyocyte stress-associated genes after 1 day of co-culture, measured by RT-qPCR, and normalized to *RPL32* and *GUSB*, and expressed relative to untreated hiPSC-CMs (*NPPA* and *NPPB*: n=11,8,9; *ANKRD1* and *ACTA1*: n=10,8,9; from 3 treatments). **d.** Representative immunofluorescence staining for cTnT, NPPA or NPPB, and DAPI following 1 day of direct co-culture of *Acomys* or *Mus* fibroblasts and hiPSC-CMs. Scale bar 100 µm. Sample sizes are listed in this group order: untreated, +*Acomys* fibroblasts, and +*Mus* fibroblasts. Data are shown as mean ± SEM. Statistical significance was assessed by one-way ANOVA with Tukey’s multiple-comparisons test or, for non-normally distributed data, Kruskal-Wallis with Dunn’s multiple-comparisons test. $*P<0.05$; $**P<0.01$; $***P<0.001$; $****P<0.0001$.

### Supplementary Figure 3

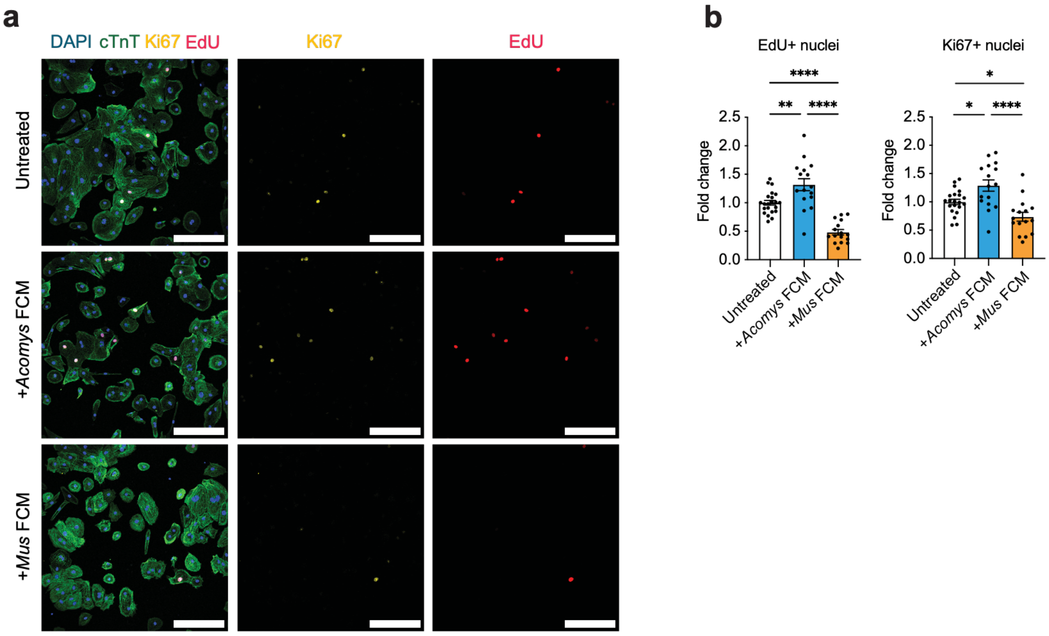

**Supplementary Figure 3. *Acomys* fibroblast secretome favors cardiomyocyte cell-cycle activity, whereas *Mus* secretome suppresses it.**

**a.** Representative immunofluorescence staining for cTnT, Ki67, EdU, and DAPI in hiPSC-CMs untreated or treated with *Acomys* or *Mus* FCM for 1 day. Scale bar 200 µm. **b.** Quantification of EdU and Ki67-positive nuclei within cTnT-positive cardiomyocytes, normalized to untreated hiPSC-CMs after treatment with *Acomys* or *Mus* FCM (EdU: n=22,16,16; Ki67: n=21,16,16; from 5 independent differentiations). Sample sizes are listed in this group order: untreated, +*Acomys* FCM, and +*Mus* FCM. Data are shown as mean ± SEM. Statistical significance was assessed by one-way ANOVA with Tukey’s multiple-comparisons test or, for non-normally distributed data, Kruskal-Wallis with Dunn’s multiple-comparisons test. $*P<0.05$; $**P<0.01$; $***P<0.001$; $****P<0.0001$.

### Supplementary Figure 4

**a**

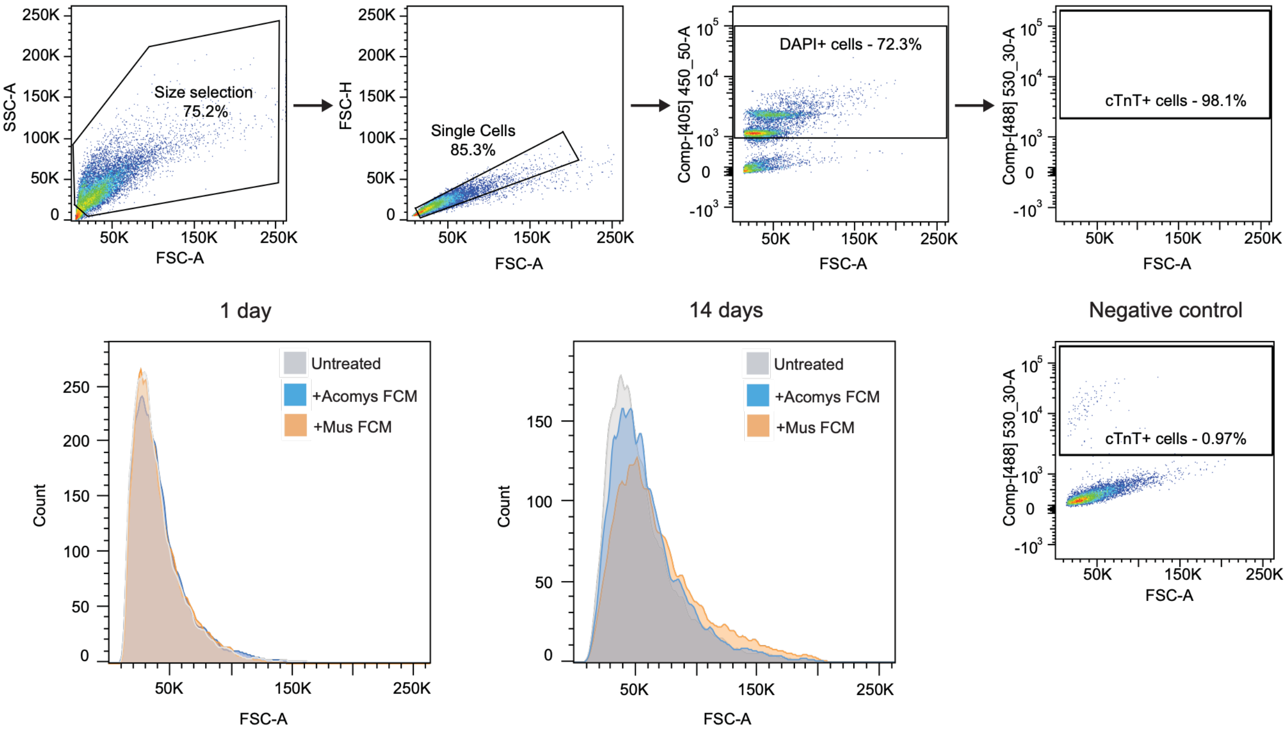

**Supplementary Figure 4. Flow-cytometry gating for cardiomyocyte size.**

**a.** Representative flow cytometry gating strategy for assessing size of hiPSC-CMs either untreated or after treatment with *Acomys* or *Mus* FCM. Unstained cells were used to define the cTnT-positive gate. Representative FSC-A distributions for cTnT-positive cardiomyocytes after 1 or 14 days of treatment are shown.

### Supplementary Figure 5

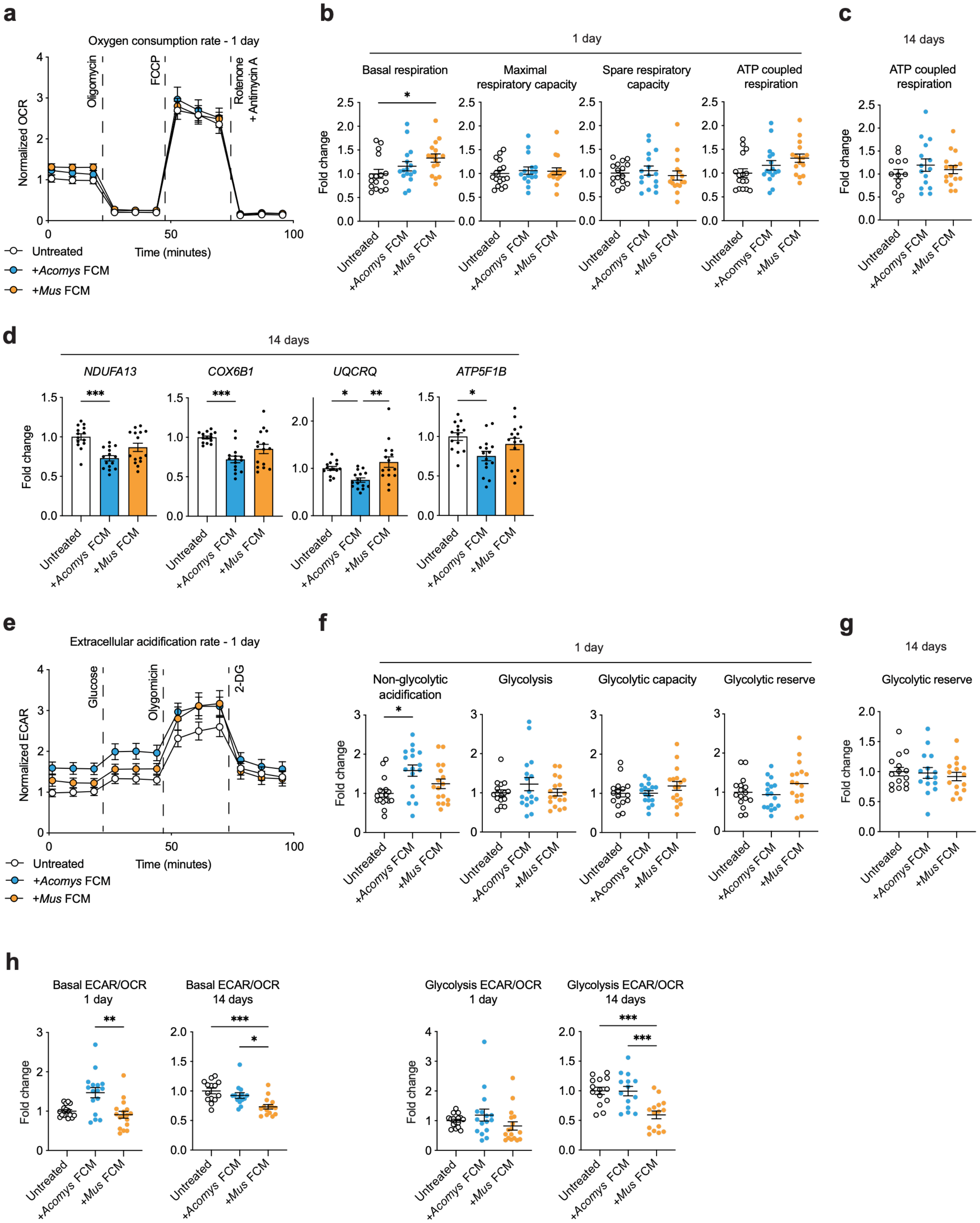

**Supplementary Figure 5. Short- and long-term FCM treatment induces divergent cardiomyocyte metabolic adaptations.**

**a.** Normalized oxygen consumption rate (OCR) of hiPSC-CMs untreated or treated with *Acomys* or *Mus* FCM for 1 day using a Seahorse analyzer. Oligomycin, FCCP, and rotenone plus antimycin A were added at the indicated time points. OCR was normalized to cell number and the untreated condition. **b.** Basal respiration, maximal respiratory capacity, spare respiratory capacity, and ATP-coupled respiration calculated from **a**. (n=16,16,16; from 3 differentiations). **c.** ATP-coupled respiration after 14 days of treatment, calculated from the mitochondrial stress test shown in **Fig. 3b.** (n=13,15,16; from 3 differentiations). **d.** Relative mRNA expression of the indicated oxidative phosphorylation-associated genes after 14 days of treatment, measured by RT-qPCR, and normalized to *RPL32* and *GUSB*, and expressed relative to untreated hiPSC-CMs (n=14,15,15; from 4 differentiations). **e.** Normalized extracellular acidification rate (ECAR) following 1 day of treatment. Glucose, oligomycin, and 2-deoxyglucose were added at the indicated time points. ECAR was normalized to cell number and the control condition. **f.** Non-glycolytic acidification, glycolysis, glycolytic capacity, and glycolytic reserve calculated from **e**. (n=16,17,17; from 3 differentiations). **g.** Glycolytic reserve after 14 days of treatment, calculated from the glycolytic stress test shown in **Fig. 3d**. (n=15,15,15; from 3 differentiations). **h.** Ratios of basal ECAR to basal OCR in the glycolysis stress test after 1 or 14 days of treatment in basal conditions or after addition of glucose. Values are expressed relative to the corresponding untreated control. Day 1 (n=16,16,17; from 3 differentiations) and day 14 (n=14,14,15; from 3 differentiations). Sample sizes are listed in this group order: untreated, +*Acomys* FCM, and +*Mus* FCM. Data are shown as mean ± SEM. Statistical significance was assessed by one-way ANOVA with Tukey’s multiple-comparisons test or, for non-normally distributed data, Kruskal-Wallis with Dunn’s multiple-comparisons test. *$P<0.05$; **$P<0.01$; ***$P<0.001$; ****$P<0.0001$.

### Supplementary Figure 6

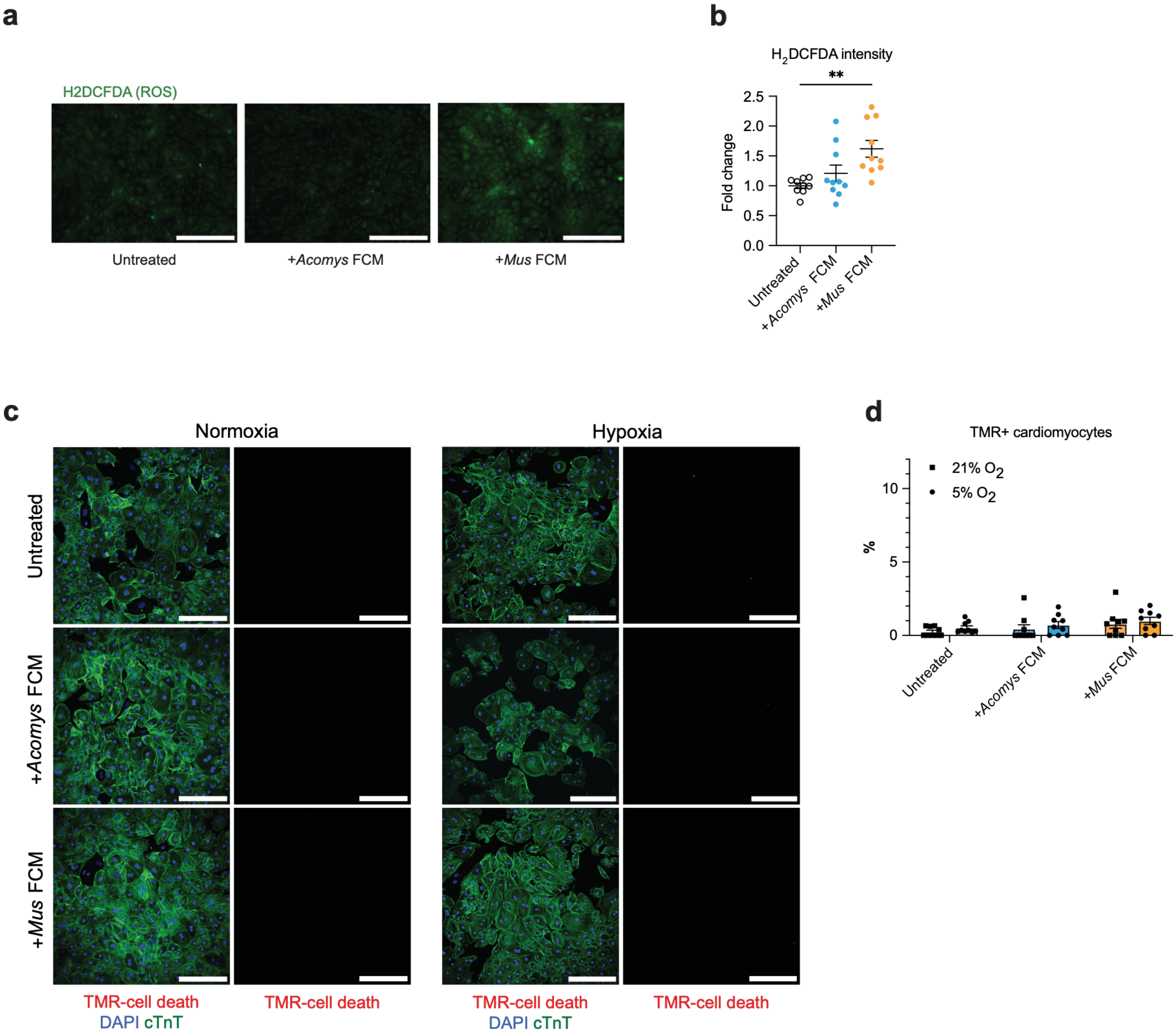

**Supplementary Figure 6. Short-term hypoxia does not increase cardiomyocyte death following FCM treatment.**

**a.** Representative $H_2DCFDA$ fluorescence images of basal reactive oxygen species (ROS) levels in hiPSC-CMs untreated or treated with *Acomys* or *Mus* FCM. Scale bar 100 µm. **b.** Quantification of $H_2DCFDA$ fluorescence intensity in **a**, normalized to untreated hiPSC-CMs (n=9,10,10; from 3 differentiations). **c.** Representative immunofluorescence images of hiPSC-CMs untreated or treated with *Acomys* or *Mus* FCM for 1 day under normoxia (21% $O_2$) or hypoxia (5% $O_2$). Cardiomyocytes were identified by cTnT staining, and cell death was detected using a TMR-labeled TUNEL assay. Nuclei were counterstained with DAPI. Scale bar 200 µm. **d.** Percentage of TMR-positive cardiomyocytes among all cTnT-positive cells under normoxia or hypoxia. Each dot represents one biological replicate. For both hypoxia and normoxia (n=9,9,9; from 3 differentiations). Sample sizes are listed in this group order: untreated, +*Acomys* FCM, and +*Mus* FCM. Data are shown as mean ± SEM. Statistical significance was assessed by one-way ANOVA with Tukey’s multiple-comparisons test (**b**) or two-way ANOVA with multiple-comparisons testing (**d**).

### Supplementary Figure 7

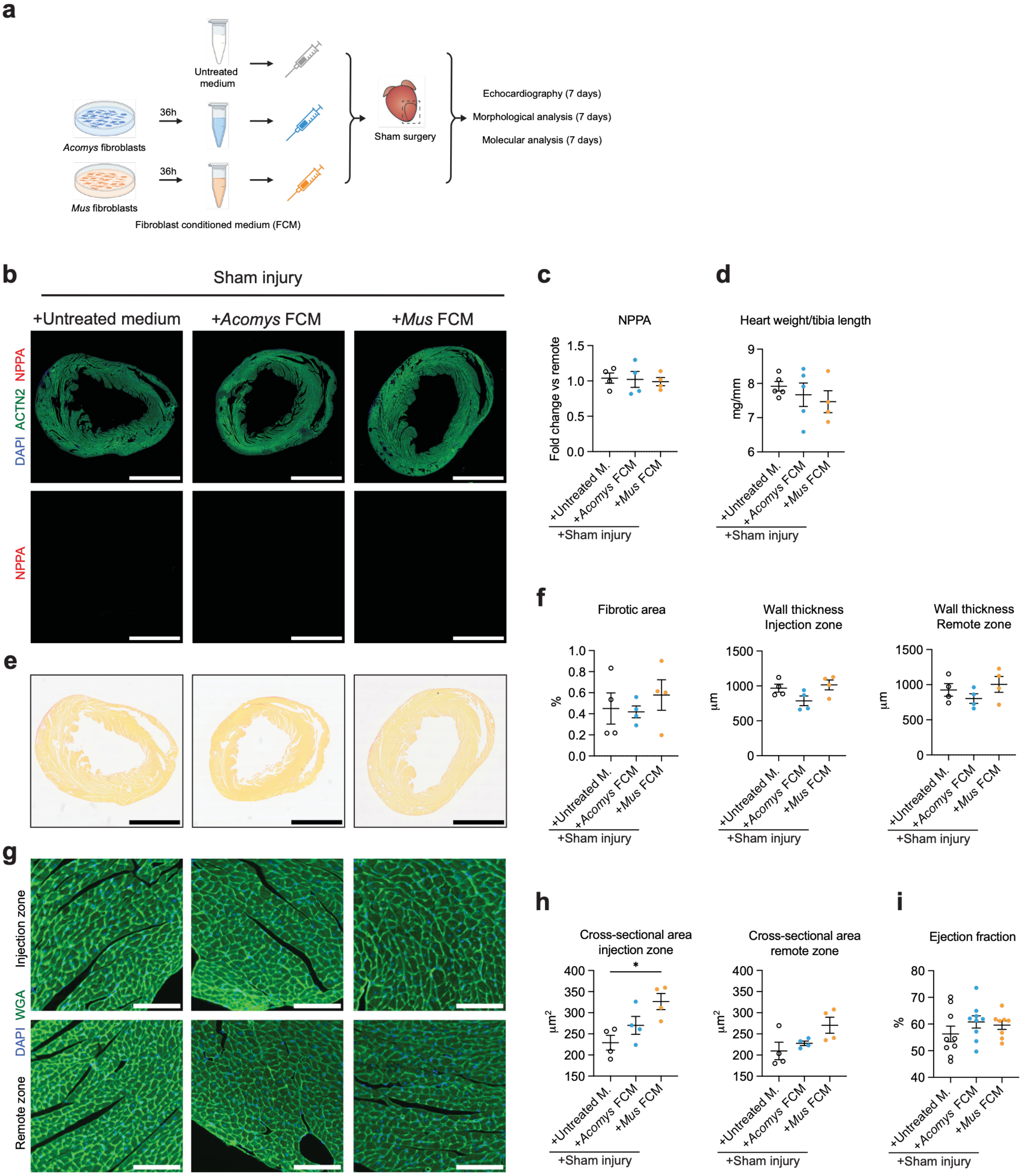

**Supplementary Figure 7. Effects of fibroblast-conditioned media in sham-operated mouse hearts.**

**a.** Workflow of the experimental design. Untreated medium or *Acomys* or *Mus* FCM was injected intramyocardially immediately after sham surgery. Seven days later, echocardiography was performed and hearts were collected for histological and molecular analyses. **b.** Representative immunofluorescence staining for ACTN2, NPPA and DAPI in transverse heart sections from the indicated groups. Scale bar 2000 µm. **c.** Quantification of the mean NPPA fluorescence intensity in **b** (n=4,4,4). **d.** Heart weight normalized to tibia length (HW/TL) in sham mice injected with untreated medium, *Acomys* or *Mus* FCM (n=5,5,4). **e.** Representative Picrosirius Red-stained transverse heart sections from the indicated groups. Scale bar 2000 µm. **f.** Quantification of the Picrosirius Red-positive area as a percentage of total cardiac cross-sectional area and mean wall thickness in injected and non-injected regions (n=4,4,4). **g.** Representative WGA and DAPI staining in injected and remote regions. Scale bar 100 µm. **h.** Quantification of the cardiomyocyte cross-sectional area at the injection and remote areas. Each dot represents the median for one animal. (n=4,4,4). **i.** Left ventricular ejection fraction 7 days after sham surgery. (n=9,9,8). Sample sizes are listed in this group order: sham + untreated medium, sham +*Acomys* FCM, and sham +*Mus* FCM. Data are shown as mean ± SEM. Statistical significance was assessed using one-way ANOVA followed by Tukey’s multiple-comparisons test. *$P<0.05$.

### Supplementary Figure 8

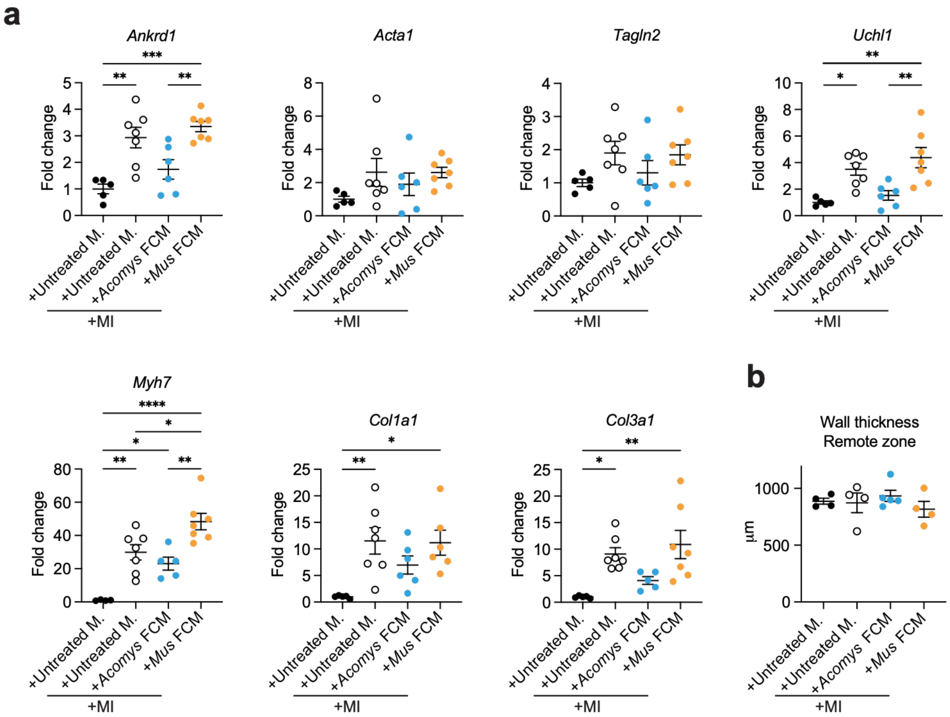

**Supplementary Figure 8. Structural and molecular analyses following myocardial infarction and FCM administration.**

**a.** Relative mRNA expression of the indicated fibrosis-associated and cardiomyocyte stress-associated genes in the infarct region 14 days after surgery, measured by RT-qPCR normalized to *Hprt* and *Rpl32* and expressed relative to the sham group receiving untreated medium (*Ankrd1, Acta1, Uchl1, Tagln2*: n=5,7,6,7; *Myh7*: n=4,7,5,7; *Col1a1*: n=5,7,6,6; *Col3a1*: n=5,7,5,7). **b.** Wall thickness in the remote myocardium 14 days after sham surgery or myocardial infarction (MI) and intramyocardial administration of untreated medium, *Acomys* or *Mus* FCM (n=4,4,5,4). Sample sizes are listed in this group order: sham + untreated medium, MI + untreated medium, MI +*Acomys* FCM, and MI +*Mus* FCM. Data are shown as mean ± SEM. Statistical significance in **a,b** was assessed by one-way ANOVA with Tukey’s multiple-comparisons test. $*P<0.05$; $**P<0.01$.

### Supplementary Figure 9

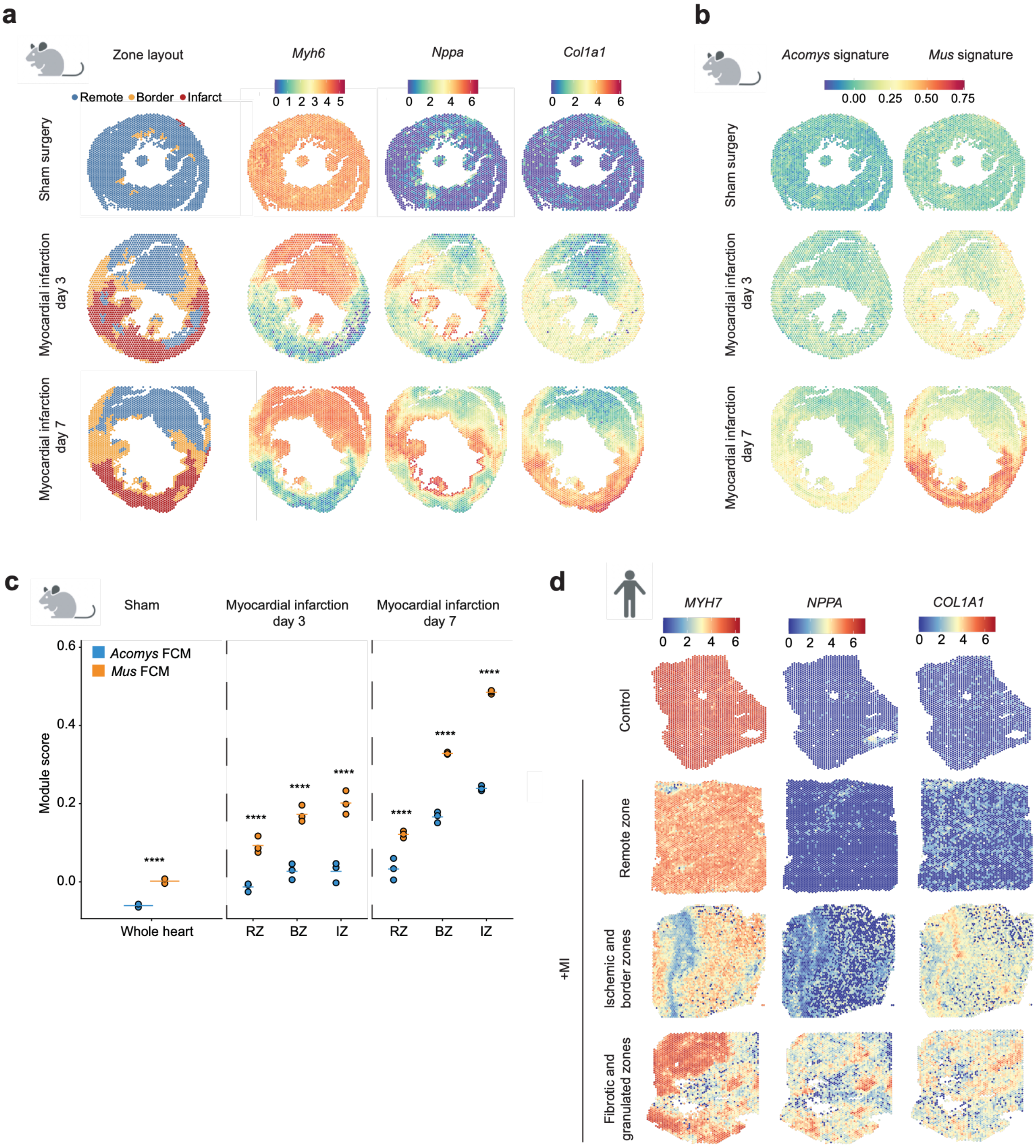

**Supplementary Figure 9. Spatial distribution of cardiomyocyte stress and fibrosis markers in mouse and human myocardium.**

**a.** Representative mouse cardiac spatial transcriptomic sections showing anatomical zone assignments and the spatial expression of *Myh6*, *Nppa* and *Col1a1* in sham hearts and hearts collected 3 or 7 days after myocardial infarction (MI). **b**. Representative mouse cardiac spatial transcriptomic sections showing anatomical zone assignments and the spatial distribution of the *Acomys* and *Mus* signature scores. Identical color scales were used for both signatures. **c**. Mean signature scores for genes encoding the top 50 secreted proteins enriched in *Acomys* or *Mus* FCM in sham hearts and in the remote zone (RZ), border zone (BZ), and infarct zone (IZ) of mouse hearts collected 3 or 7 days after myocardial infarction (MI). Sham, n=2; MI day 3, n=3; MI day 7, n=3. Each dot represents one heart. **d.** Representative human cardiac spatial transcriptomic sections showing the expression of *MYH7*, *NPPA*, and *COL1A1* across control, remote, ischemic/border, fibrotic and granulation tissue regions. For each gene, the same color scale was used across sections. Scales differ between genes. Data are shown as mean ± SEM. Differences between the *Acomys* and *Mus* signature scores in **c** were assessed using linear mixed-effects models. $*P<0.05$; $**P<0.01$; $***P<0.001$; $****P<0.0001$.

### Supplementary Table 1. Antibody list.

| Antibody | Company | Catalog num. | Host | Working dilution | Antigen retrieval |
|---|---|---|---|---|---|
| **Primary antibodies** | | | | | |
| Cardiac troponin T | Abcam | ab8295 | Mouse | 1:500 (hiPSC-CMs) | No |
| Cardiac troponin T | Abcam | ab45932 | Rabbit | 1:500 (hiPSC-CMs)<br>1:2000 (flow cyt.) | No |
| α-Actinin | Sigma | A7811 | Mouse | 1:500 (hiPSC-CMs) | No |
| α-Actinin | Sigma | HPA008315 | Rabbit | 1:250 (heart) | Yes |
| Ki67 | Abcam | ab15580 | Rabbit | 1:500 (hiPSC-CMs) | No |
| α-SMA | Abcam | ab32575 | Rabbit | 1:500 (fibroblasts) | No |
| ANP (NPPA) | Merck | CBL66 | Mouse | 1:500 (hiPSC-CMs)<br>1:500 (heart) | No<br>Yes |
| BNP (NPPB) | Affinity biosciences | DF6902 | Rabbit | 1:500 (hiPSC-CMs) | No |
| **Secondary antibodies** | | | | | |
| Donkey anti-Mouse IgG (H+L) – 488 | Invitrogen | A-21202 | Donkey | 1:500 (hiPSC-CMs) | NA |
| Donkey anti-Rabbit IgG (H+L) – 488 | Invitrogen | A-21206 | Donkey | 1:500 (hiPSC-CMs)<br>1:250 (heart)<br>1:4000 (flow cyt.) | NA |
| Donkey anti-Mouse IgG (H+L) – 568 | Invitrogen | A-10037 | Donkey | 1:500 (hiPSC-CMs)<br>1:250 (heart) | NA |
| Donkey anti-Rabbit IgG (H+L) – 568 | Invitrogen | A-10042 | Donkey | 1:500 (hiPSC-CMs) | NA |
| Chicken anti-Rabbit IgG (H+L) – 647 | Invitrogen | A-21443 | Chicken | 1:500 (fibroblasts) | NA |

**Supplementary Table 2. Primer sequences.**

| Amplicon | Species | Forward sequence (5’ → 3’) | Reverse sequence (5’ → 3’) |
| --- | --- | --- | --- |
| ***RPL32*** | ***Homo sapiens*** | CAACGTCAAGGAGCTGGAAG | TGGGGTTGGTGACTCTGATG |
| ***GUSB*** | ***Homo sapiens*** | CCACCTAGAATCTGCTGGCTAC | GTGCCCGTAGTCGTGATACCAA |
| *NPPA* | *Homo sapiens* | CCGTGAGCTTCCTCCTTTTA | CCAAATGGTCCAGCAAATTC |
| *NPPB* | *Homo sapiens* | CTCCAGAGACATGGATCCCC | GTTGCGCTGCTCCTGTAAC |
| *ANKRD1* | *Homo sapiens* | CTGATTATGTATGGCGCGGA | TCTCTCTGAGGCTGTCGAAT |
| *ACTA1* | *Homo sapiens* | GCTACCCGCCCAGAAACTA | GCCATTGTCGCACACGAG |
| *MYL2* | *Homo sapiens* | CCTTTCCACCATGGCACCTAA | GAAGCCATCCCTGTTCTGGT |
| *CASQ2* | *Homo sapiens* | GCCTCTACTACCATGAGCCG | TTATGTTCAAGGACCTGGGC |
| *KCNJ2* | *Homo sapiens* | ACCGCTACAGCATCGTCTCT | TCCACACACGTGGTGAAGAT |
| *NDUFA13* | *Homo sapiens* | GCGCCTACAAATCGAGGACT | ATCTGCAAGGTCCTCCGGTC |
| *COX6B1* | *Homo sapiens* | CCGGGGTGCCTTTAGGATT | AAGGGGCGGTCTTGTAGTTC |
| *UQCRQ* | *Homo sapiens* | TCAGCTACAGCTTGTCACCG | GCGCAGAACATTGGGGATTC |
| *ATP5F1B* | *Homo sapiens* | TTGCGGAGACTCACCCCTTC | CCGCATAGTCCCTGACAGGATG |
| *ACTC1* | *Homo sapiens* | ATGTGTGACGACGAGGAGAC | ACCCACCATAACTCCCTGGT |
| ***Rpl32*** | ***Mus musculus*** | GGGTGCGGAGAAGGTTCAAG | ATCTCAGCACAGTAAGATTTGTTGC |
| ***Hprt*** | ***Mus musculus*** | AGCCTAAGATGAGCGCAAGT | ATGGCCACAGGACTAGAACA |
| *Nppa* | *Mus musculus* | GGTAGGATTGACAGGATTGGAG | GCTTAGGATCTTTTGCGATCTG |
| *Nppb* | *Mus musculus* | AGAGCAATTCAAGATGCAGAAGC | CTGCCTTGAGACCGAAGGAC |
| *Acta1* | *Mus musculus* | CTAGACACCATGTGCGACGA | GCAAAGCCAGCTTTCACCAG |
| *Ankrd1* | *Mus musculus* | GAGTATAAACGGACGGCACT | CAGTGGATGGCTGTGGATTC |
| *Myh7* | *Mus musculus* | TGACGCAGGAGAGCATCAT | GAGTGCATTTAACTCAAAGTCCTTC |
| *Uchl1* | *Mus musculus* | GTTTCGAGAAGAACGAGGCCA | ATGGTTCACTGGAAAGGGCAT |
| *Tagln2* | *Mus musculus* | TCTTGGACGCTCTTTGCCAT | ATCTTCTGCTGCACCTCTCG |
| *Col1a1* | *Mus musculus* | AATGCAATGAAGAACTGGACTG | CCCTCGACTCCTACATCTTCTG |
| *Col3a1* | *Mus musculus* | ATAAGCCCTGATGGTTCTCG | ATGCATGTTTCCCCAGTTTC |

Reference genes are highlighted in bold
